# Recovery of Consciousness from Anesthesia through a Rapid Critical Transition Preceded by Neural Preparation

**DOI:** 10.64898/2026.12.05.771547

**Authors:** Hangzuo Liu, Yumeng Xin, Suyue Zheng, Liyuan Xie, Lieliang Zhang, Shan Yu, Hui Huang, Ning Liu

**Affiliations:** State Key Laboratory of Cognitive Science and Mental Health, Institute of Biophysics, Chinese Academy of Sciences, Beijing, China; College of Life Sciences, University of Chinese Academy of Sciences, Beijing, China; Department of Neurosurgery, the Second Affiliated Hospital of Nanchang University, Nanchang, China; Department of Neurosurgery, the First Affiliated Hospital of Nanchang University, Nanchang, China; Laboratory of Brain Atlas and Brain-inspired Intelligence, Institute of Automation, Chinese Academy of Sciences, Beijing 100190, China; School of Artificial Intelligence, University of Chinese Academy of Sciences, Beijing 100049, China; State Key Laboratory of Brain Cognition and Brain-inspired Intelligence Technology, Chinese Academy of Sciences, Beijing 100190, China; School of Future Technology, University of Chinese Academy of Sciences, Beijing 100049, China

**Keywords:** recovery of consciousness, general anesthesia, brain criticality, neuronal avalanches, neural preparation, brain state transitions, directed functional connectivity, stereoelectroencephalography

## Abstract

The return of behavioral responsiveness marks recovery of consciousness from anesthesia, yet how the brain reaches this endpoint remains poorly understood. Using continuous stereoelectroencephalography from patients emerging from propofol-based anesthesia, we align recovery trajectories to participant-specific change points in neuronal avalanche propagation. This reveals a rapid (∼40 s) group-level transition from a subcritical-like regime toward near-critical dynamics, beginning before recorded behavioral responsiveness. Notably, this transition is preceded by a distinct preparatory state characterized by a transient peak in long-range temporal correlations and enhanced directed connectivity from subcortical and limbic networks to frontoparietal control and default mode networks. Joint state-space analysis distinguishes this state from earlier anesthesia and subsequent wakefulness. Following the transition, increases in sensory-motor network output precede those in attention-related and higher-order networks. Together, these findings reveal a staged neurodynamic process through which the brain prepares for, transitions toward, and progressively restores wakefulness.

## Introduction

Recovery from general anesthesia is clinically recognized when purposeful responsiveness returns. Yet this behavioral endpoint may be preceded by an ongoing neural transition, raising a fundamental question: what fine-grained neural dynamics enable the brain to enter a wakefulness-supporting regime? General anesthesia provides a reversible and pharmacologically controlled state of unconsciousness and shares important features with sleep and coma^1^, making it a valuable model for investigating transitions between conscious and unconscious states. Resolving this process is therefore important not only for understanding recovery from anesthesia, but also for revealing how consciousness re-emerges from unconscious states.

Previous studies have shown that anesthetic-induced unresponsiveness is associated with altered cortical activity, reduced large-scale integration, and disrupted directed communication across brain networks^2–4^. However, these anesthesia-wakefulness contrasts do not resolve how the brain traverses recovery. Even the timing of the neural transition remains uncertain. Reported estimates of the recovery window vary substantially, from changes within minutes^5–7^ to slower changes over more extended periods^8–10^, likely reflecting differences in behavioral sampling and in how neural dynamics are measured across studies^8,11^. A temporally precise neural marker is therefore needed to locate the neural transition underlying recovery, beyond behavioral responsiveness alone.

Criticality-related avalanche dynamics provide a principled basis for such a marker. Originating from statistical physics, criticality describes how complex systems organize their dynamics across ordered, disordered, and near-critical regimes^12^. In the brain, this framework can be operationalized through neuronal avalanches, whose spatial and temporal statistics provide a tractable measure of large-scale event-cascade dynamics^12,13^. Criticality-related dynamics have been observed across species and recording modalities^14–16^ and linked to efficient information transmission, broad dynamic range, and the regulation of excitatory/inhibitory balance^12,15,17^. Thus, avalanche-based criticality is well suited for tracking neural state transitions during the recovery of consciousness (ROC) and testing whether recovery reflects a gradual drift toward wakefulness or a rapid reconfiguration of neural propagation.

Despite this conceptual fit, criticality-related studies of anesthesia remain limited, and even fewer have used this framework to capture the fine-grained temporal evolution of ROC^9,18–21^. Among the few studies that have examined state transitions, most have focused on loss of consciousness (LOC) rather than recovery. This emphasis leaves the recovery process less well resolved, because LOC and ROC appear to be asymmetric processes^5,7,9,20,21^. A further limitation is that commonly used human recording modalities only partially capture the spatiotemporal organization: functional magnetic resonance imaging (fMRI) provides broad spatial coverage but limited temporal resolution, whereas electroencephalography (EEG) and magnetoencephalography provide millisecond precision but reduced anatomical specificity^5,7,9,10^. Invasive animal studies provide more direct access to neural activity, but recordings have often been confined to selected cortical regions^22,23^. Thus, the fine-grained brain dynamics and distributed network reorganization underlying human ROC remain unresolved.

Here, we employed stereoelectroencephalography (sEEG) recordings obtained from patients with epilepsy during recovery from propofol-based general anesthesia, allowing us to examine distributed cortical and subcortical dynamics during ROC with high temporal resolution. We used avalanche-based criticality analysis to identify an intrinsic neural transition window during recovery. We then examined how functional network dynamics and directed inter-network communication were reorganized around this transition, supporting the return toward wakefulness.

## Materials and Methods

Human sEEG recordings were obtained from seven patients with epilepsy implanted with a total of 1,248 electrode contacts under propofol-based general anesthesia. Continuous neural and behavioral data were collected during recovery from anesthesia until full awakening. Behavioral awakening was defined as the recovery of consistent, purposeful responses to verbal commands. Written informed consent was obtained from all participants or legal guardians, and the study was approved by the Ethics Committee of the Second Affiliated Hospital of Nanchang University. Detailed participant, anesthetic, and behavioral assessment procedures are provided in *Supplementary Materials*.

Electrode locations were determined by co-registering pre-implantation magnetic resonance imaging (MRI) with post-implantation computed tomography (CT) and assigning gray-matter contacts to anatomical regions and large-scale functional networks using the Brainnetome Atlas and Yeo network parcellation^24,25^ (Fig. 1B). After rejecting contacts with artifacts or epileptiform activity, 827 retained gray-matter contacts were assigned to eight networks (Table 1, Fig. 1A): visual (VIS), somatomotor (SMN), dorsal attention (DAN), ventral attention (VAN), limbic (LIM), frontoparietal control (FPN), default mode (DMN), and subcortical (SUB) networks. sEEG signals were recorded at 2,000 Hz and resampled to 250 Hz. For each participant, signals were re-referenced to the common average of all retained gray matter contacts. Data used for Granger causality (GC) analysis were not band-pass filtered, following multivariate GC (MVGC) recommendations^26^. For other analyses, data were band-pass filtered between 0.1 and 100 Hz.

**Fig. 1.**
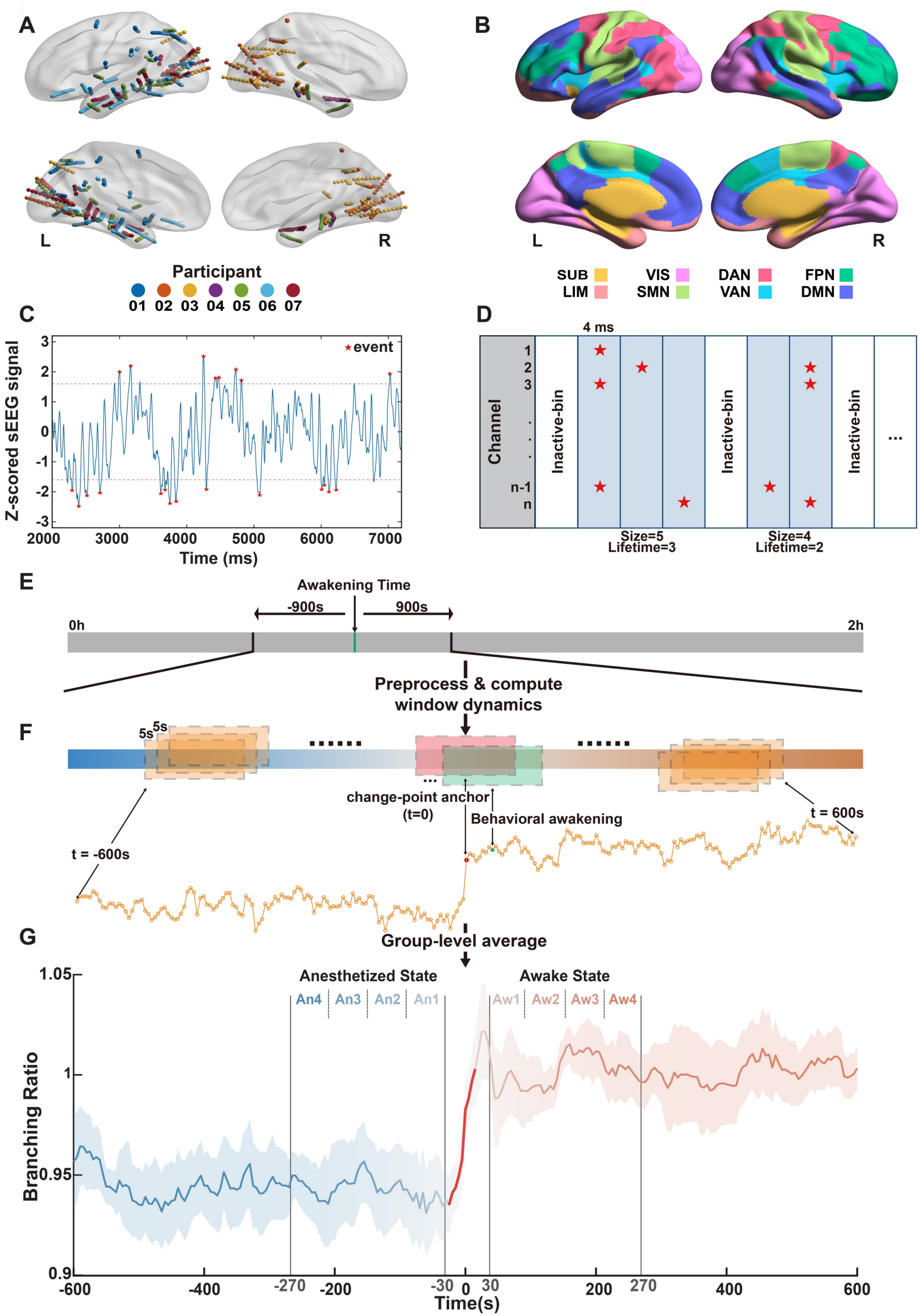
Analytical workflow for characterizing avalanche dynamics during recovery of consciousness (ROC). (**A)** Distribution of recording sites across seven participants, with each participant represented by a distinct color. Only sites located in gray matter and retained after manual inspection are shown. (**B)** Parcellation of brain networks: SUB (subcortical network), LIM (limbic network), VIS (visual network), SMN (somatomotor network), DAN (dorsal attention network), VAN (ventral attention network), FPN (frontoparietal control network), and DMN (default mode network). **(C)** Event detection by applying positive and negative thresholds (red dotted lines) to z-normalized stereoelectroencephalography (sEEG) signals. Red stars indicate detected events. (**D)** Definition of neuronal avalanches, with avalanche size as the total number of events and avalanche lifetime as the number of time bins within each avalanche bounded by inactive bins. (**E-F)** Sliding-window analysis and change-point anchoring. From the 2-h continuous recording, a 30-min segment centered on behavioral awakening was extracted. Sliding windows (60-s width, 5-s step) were applied to generate sequential data segments for dynamic analysis. The branching ratio and other analytical measures were then computed for each sliding window, and the change-point anchor was identified based on the temporal profile of the branching ratio. **(G)** Group-level branching ratios aligned to participant-specific change-point anchors (t = 0). The gradient line represents mean values with standard error of the mean (SEM) shading, with periods of significant increase from cluster-based permutation testing highlighted in red (α = 0.05, cluster α = 0.05, based on cluster size). Two segments around the change-point anchor (t = 0) were extracted, defined as the anesthetized state (-270 to -30 s) and the awake state (30 to 270 s). To characterize the temporal dynamics from anesthesia to wakefulness, each state was partitioned into four 60-s substates. Gray vertical lines indicate the boundaries of anesthetized and awake states, and gray vertical dashed lines indicate substate boundaries.

**Table 1.**
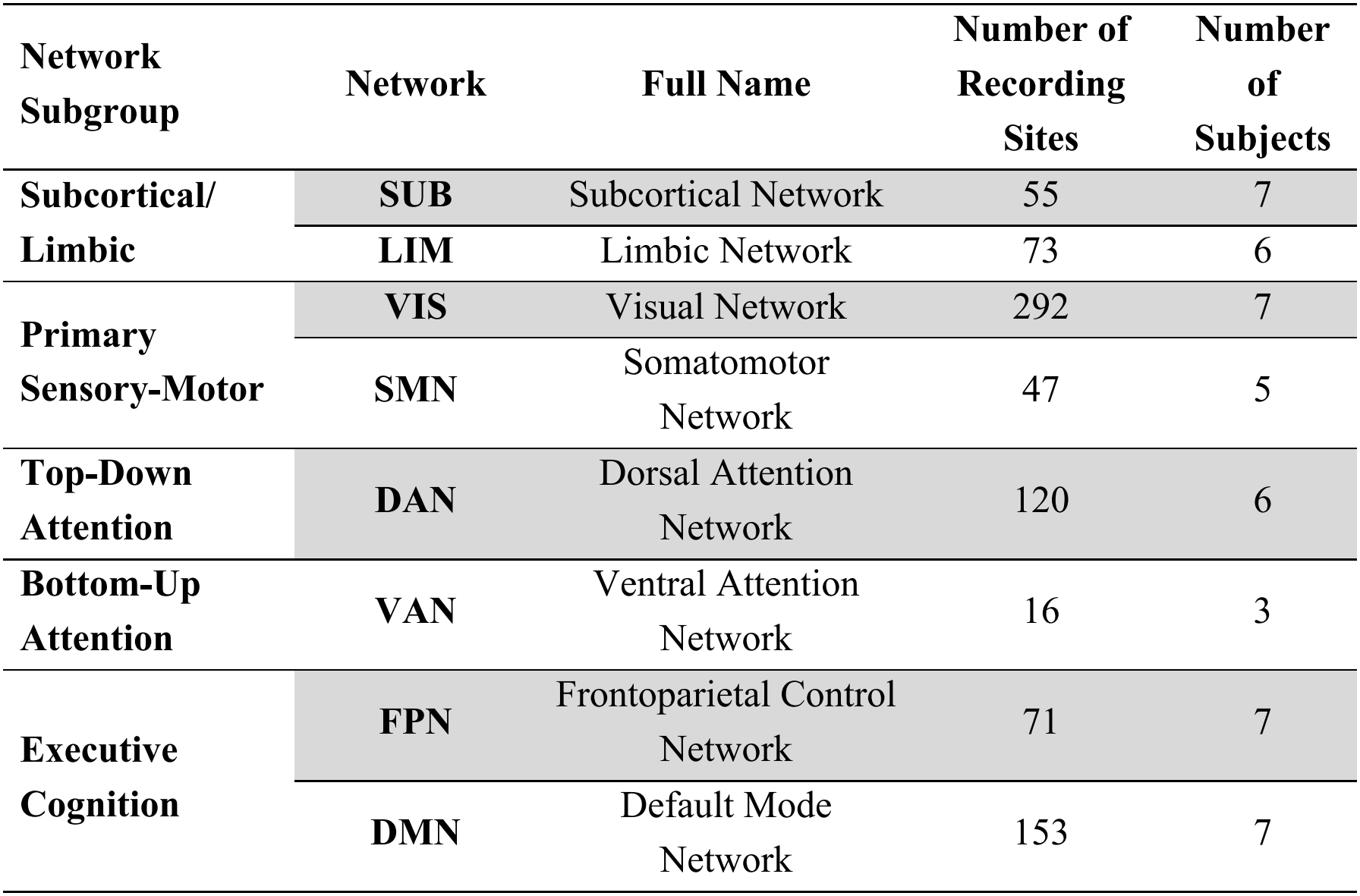
Distribution of sEEG recording sites across functional networks.

| **Network Subgroup** | **Network** | **Full Name** | **Number of Recording Sites** | **Number of Subjects** |
|---|---|---|---|---|
| **Subcortical/ Limbic** | **SUB** | Subcortical Network | 55 | 7 |
|  | **LIM** | Limbic Network | 73 | 6 |
| **Primary Sensory-Motor** | **VIS** | Visual Network | 292 | 7 |
|  | **SMN** | Somatomotor Network | 47 | 5 |
| **Top-Down Attention** | **DAN** | Dorsal Attention Network | 120 | 6 |
| **Bottom-Up Attention** | **VAN** | Ventral Attention Network | 16 | 3 |
| **Executive Cognition** | **FPN** | Frontoparietal Control Network | 71 | 7 |
|  | **DMN** | Default Mode Network | 153 | 7 |

Data were segmented into 60-s sliding windows with a 5-s step (Fig. 1E&F). Avalanche-based criticality analysis was used to quantify whole-brain propagation dynamics^13^. For each sliding window, positive and negative sEEG peaks were discretized into binary events, and neuronal avalanches were defined as sequences of consecutive active time bins bounded by inactive bins (Fig. 1C&D). Participant-specific event thresholds were calibrated using the stable awake period (Fig. S1A), such that the avalanche lifetime exponent approached the canonical value of −2^12^. Avalanche size and lifetime distributions were fitted with power-law and exponential models using maximum likelihood estimation, and model preference was assessed using log-likelihood ratios (LLRs) (Fig. S1B&C). For each sliding window, the branching ratio was calculated by averaging the ratio of event counts in each time bin to those in its immediately preceding active bin, providing an index of activity propagation during ROC. For each participant, a change-point anchor was identified as the time point that best divided the branching-ratio trajectory into two segments within ±120 s of behavioral awakening and was used for temporal alignment across participants.

For subsequent analyses, the periods from −270 to −30 s and from 30 to 270 s relative to the change-point anchor were each divided into four consecutive 60-s windows, defining anesthetized substates (An4–An1) and awake substates (Aw1–Aw4), respectively. Detrended fluctuation analysis (DFA) was performed at the single-contact level to quantify long-range temporal correlations (LRTCs) in frequency-specific amplitude envelopes^27^. DFA exponents were averaged across contacts within each functional network for each participant and window. Directed inter-network communication was assessed using frequency-domain GC implemented in the MVGC toolbox^26^. Signals were averaged within each network, GC values were estimated for all directed network pairs, and outgoing and incoming GC strength were summarized at the network level^28^.

Principal component analysis (PCA)-based state-space trajectory analysis was used to integrate DFA and directed-connectivity features. To capture the temporal evolution of recovery, these features were calculated for all 60-s sliding windows from −270 to −30 s and from 30 to 270 s relative to the change-point anchor. For each aligned sliding window, DFA exponents from the eight networks and directed connectivity strengths among all network pairs were averaged across participants and combined into a group-level feature matrix. Feature columns were standardized before PCA, and the first three principal components (PCs) were used for visualization and k-means clustering.

Statistical analyses were performed using linear mixed-effects models (LMMs), with substate included as a fixed effect and participant as a random effect. Temporal subwindows and contact subsets were treated as repeated measures nested within participants. False discovery rate (FDR) correction was applied for multiple comparisons unless otherwise specified.

Detailed procedures for avalanche analysis, DFA, GC, PCA, clustering, and statistical testing are provided in *Supplementary Materials*.

## Results

### Neuronal avalanche analysis of whole-brain dynamics

To establish a neural time axis for recovery, we first quantified whole-brain avalanche propagation using the branching ratio. Because avalanche statistics can be influenced by the number of recorded contacts, participant-specific event thresholds were calibrated using the stable awake period (300-600 s after behavioral awakening). At the selected thresholds, awake-state avalanche lifetime exponents approached the canonical value of −2 and branching ratios were close to 1 (Fig. S1A), as expected for near-critical awake dynamics^12^. This participant-specific calibration provided a common awake-state reference for tracking propagation dynamics across recovery.

Individual branching-ratio trajectories showed recovery-related increases around behavioral awakening, with variation in their temporal profiles (Fig. S2). To characterize the transition at the group level, trajectories were aligned to participant-specific change-point anchors, which ranged from 75 s before to 5 s after recorded behavioral awakening (Fig. S2). The aligned group trajectory showed a sharp increase (Fig. 1G), and cluster-based permutation testing identified a significant positive slope from −25 s to +15 s relative to the anchor (p < 0.05), defining an approximately 40-s avalanche-propagation transition window. The onset of this aligned transition preceded recorded behavioral awakening across participants.

Next, we compared avalanche statistics between the anesthetized substates (An4-An1) and awake substates (Aw1-Aw4) defined relative to the change-point anchors. Anesthesia was associated with lower branching ratios and avalanche exponents that deviated further from the canonical critical values (anesthetized vs. awake: size exponent, −1.559 ± 0.170 vs. −1.451 ± 0.170, p = 0.002; lifetime exponent, −2.154 ± 0.077 vs. −2.020 ± 0.064, p < 0.001; branching ratio, 0.943 ± 0.048 vs. 1.002 ± 0.039, p < 0.001; Fig. S3), consistent with a propagation-suppressed, subcritical-like regime.

To assess the robustness of these findings, we repeated the branching-ratio analysis across a range of thresholds, compared power-law and exponential fits, and examined phase-shuffled surrogate data. These analyses supported the stability of the transition profile and the preferential fit of power-law models to the observed avalanche distributions (Fig. S1B-D; *Supplementary Materials*).

### DFA of functional networks

Having defined the avalanche-propagation transition window, we next examined how functional network dynamics were reorganized around this transition. We first used DFA to quantify LRTCs in functional network activity, thereby characterizing changes in temporal-correlation structure.

Broadband summary DFA revealed a non-monotonic temporal profile rather than a simple gradual progression from anesthesia (An4-An1) to wakefulness (Aw1-Aw4). At the whole-brain level (Fig. 2A), DFA exponents peaked just before the avalanche-propagation transition (An1 vs. An4: p = 0.007) and then decreased after the transition (An1 vs. Aw1: p < 0.001). At the network level (Fig. 2B-I), functional networks showed a broadly similar profile, with elevated DFA exponents before the transition that reached significance in certain networks (An1 vs. An4: SUB, p = 0.0257; DAN, p = 0.006; FPN, p = 0.015; DMN, uncorrected p = 0.039; An2 vs. An4: VIS, p < 0.001), followed by a significant An1-to-Aw1 decrease in all networks (An1 vs. Aw1, all ps < 0.001). Together, the non-monotonic whole-brain profile and accompanying network-level changes reveal a pre-transition reorganization of temporal-correlation structure, suggesting a preparatory phase before consciousness recovery.

**Fig. 2.**
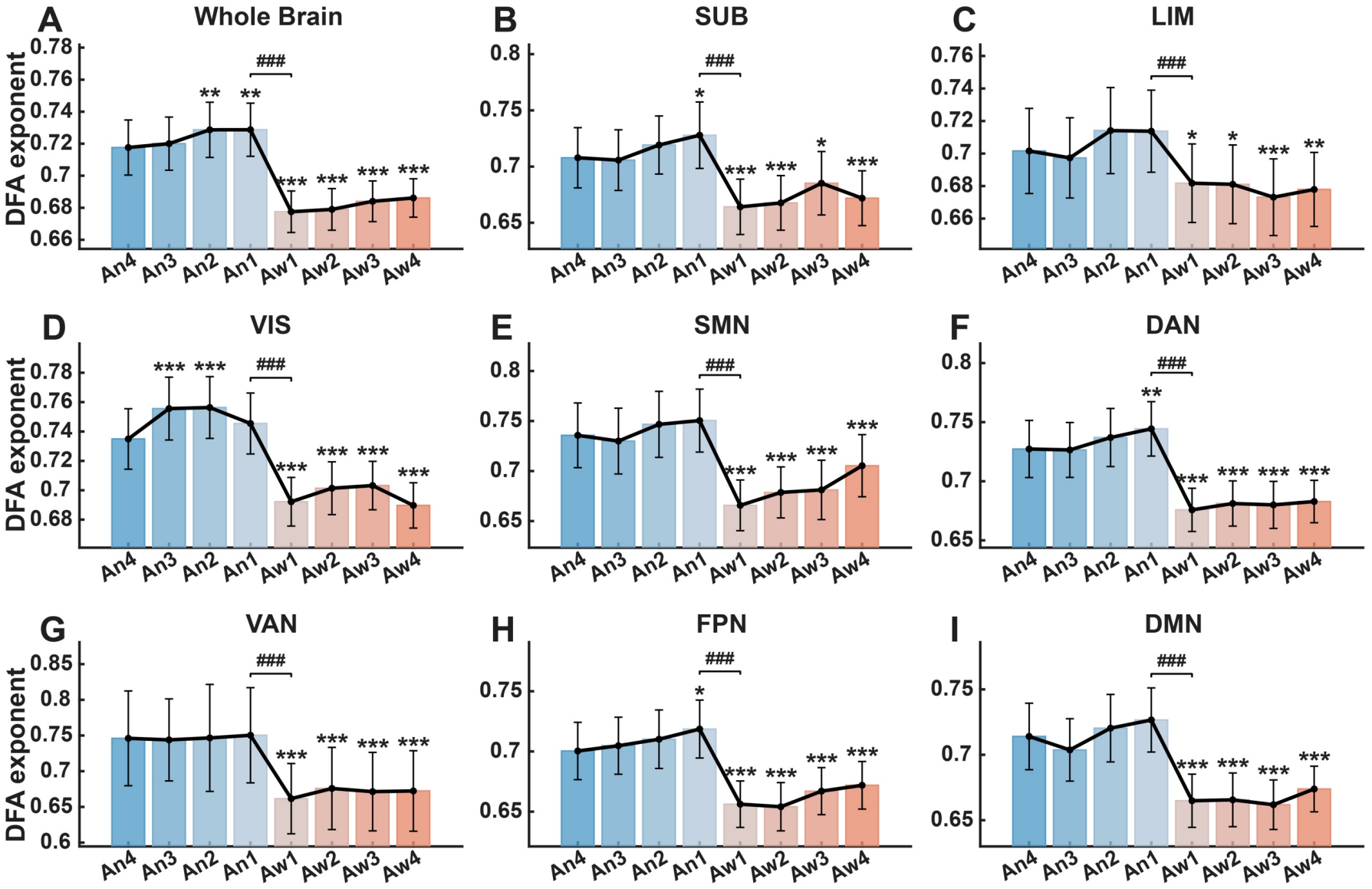
Detrended fluctuation analysis (DFA) exponents from anesthesia to wakefulness. DFA exponents averaged across the six frequency bands at the whole-brain level (A) and across eight functional networks (B–I) from anesthesia to wakefulness. Blue bars indicate anesthesia substates (An4-An1) and red bars indicate awake substates (Aw1-Aw4). Asterisks indicate comparisons with An4 (*, p < 0.05; **, p < 0.01; ***, p < 0.001); number signs indicate the An1-Aw1 comparison (^###^, p < 0.001); linear mixed-effects model (LMM) with false discovery rate (FDR) correction. Error bars represent the standard error of the mean (SEM).

Frequency-specific DFA analyses revealed variations across bands (Fig. S4), with a significant pre-transition increase in theta (An1 vs. An4, p = 0.027) and nominal increases in alpha (An2 and An1 vs. An4, uncorrected ps = 0.017 and 0.023). In contrast, DFA exponents decreased significantly from An1 to Aw1 across all six frequency bands (theta, p = 0.042; alpha, p = 0.001; others, ps < 0.001). These findings reveal frequency-dependent changes in temporal-correlation structure before the transition, followed by significant decreases across frequency bands after the transition.

### GC analysis of directed connectivity among functional networks

We then examined how directed inter-network communication was reorganized around the avalanche-propagation transition and whether the pre-transition period formed a preparatory network configuration. To this end, we examined outgoing and incoming GC strength, together with state-specific difference matrices relative to An4.

Earlier anesthetized substates showed minimal changes: An3 and An2 exhibited largely stable GC-strength profiles and few edge-level differences from An4 (Figs. 3 and 4A&B). In contrast, An1 showed a distinct pre-transition configuration. Outgoing GC strength from SUB and LIM increased, while incoming GC strength into DAN, FPN, and DMN increased (An1 vs. An4: SUB, p < 0.001; LIM, p = 0.028; DAN, p = 0.049; FPN, uncorrected p = 0.046; DMN, p = 0.001; Fig. 3). Difference matrices further showed that this effect was concentrated in directed connections from SUB/LIM toward higher-order cortical networks, particularly DMN (Fig. 4C). The increased directed connectivity from SUB/LIM to FPN/DMN observed at An1 was no longer evident at Aw1 (Fig. S10), supporting the transient nature of this interaction. Together with the DFA results, this pattern provides convergent evidence for a preparatory state immediately before the transition, with its clearest network-level expression at An1. This An1-centered profile distinguished the preparatory state from both the preceding late-anesthesia period and the subsequent awake state.

**Fig. 3.**
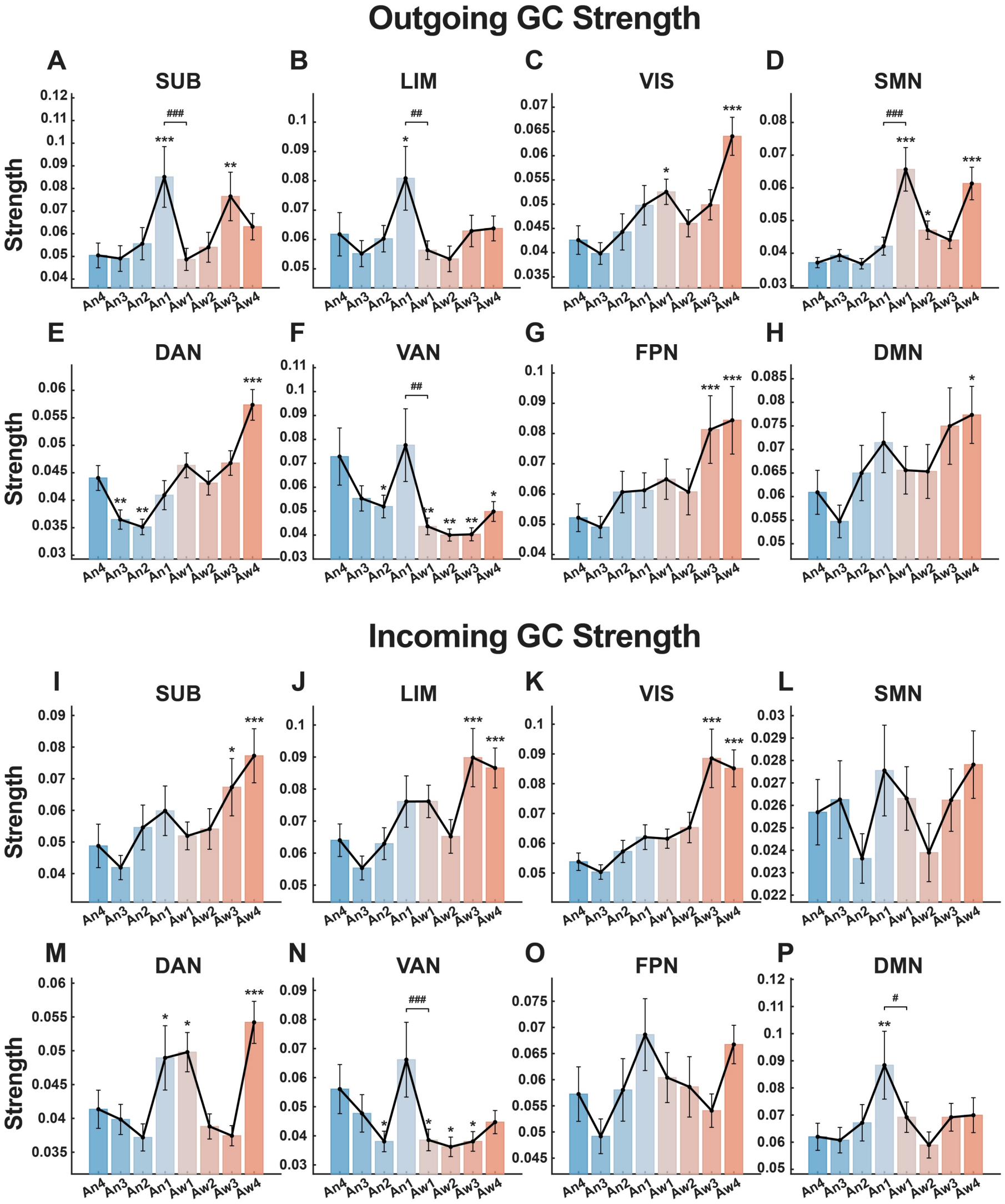
Outgoing and incoming Granger causality (GC) strength across functional networks from anesthesia to wakefulness. Outgoing GC strength (A-H) and incoming GC strength (I-P) of eight functional networks across anesthetized (An4-An1, blue) and awake (Aw1-Aw4, red) substates. Asterisks indicate comparisons with An4 (*, p < 0.05; **, p < 0.01; ***, p < 0.001); number signs indicate the An1-Aw1 comparison (^#^, p < 0.05; ^##^, p < 0.01; ^###^, p < 0.001); linear mixed-effects model (LMM) with false discovery rate (FDR) correction. Error bars represent the SEM.

**Fig. 4.**
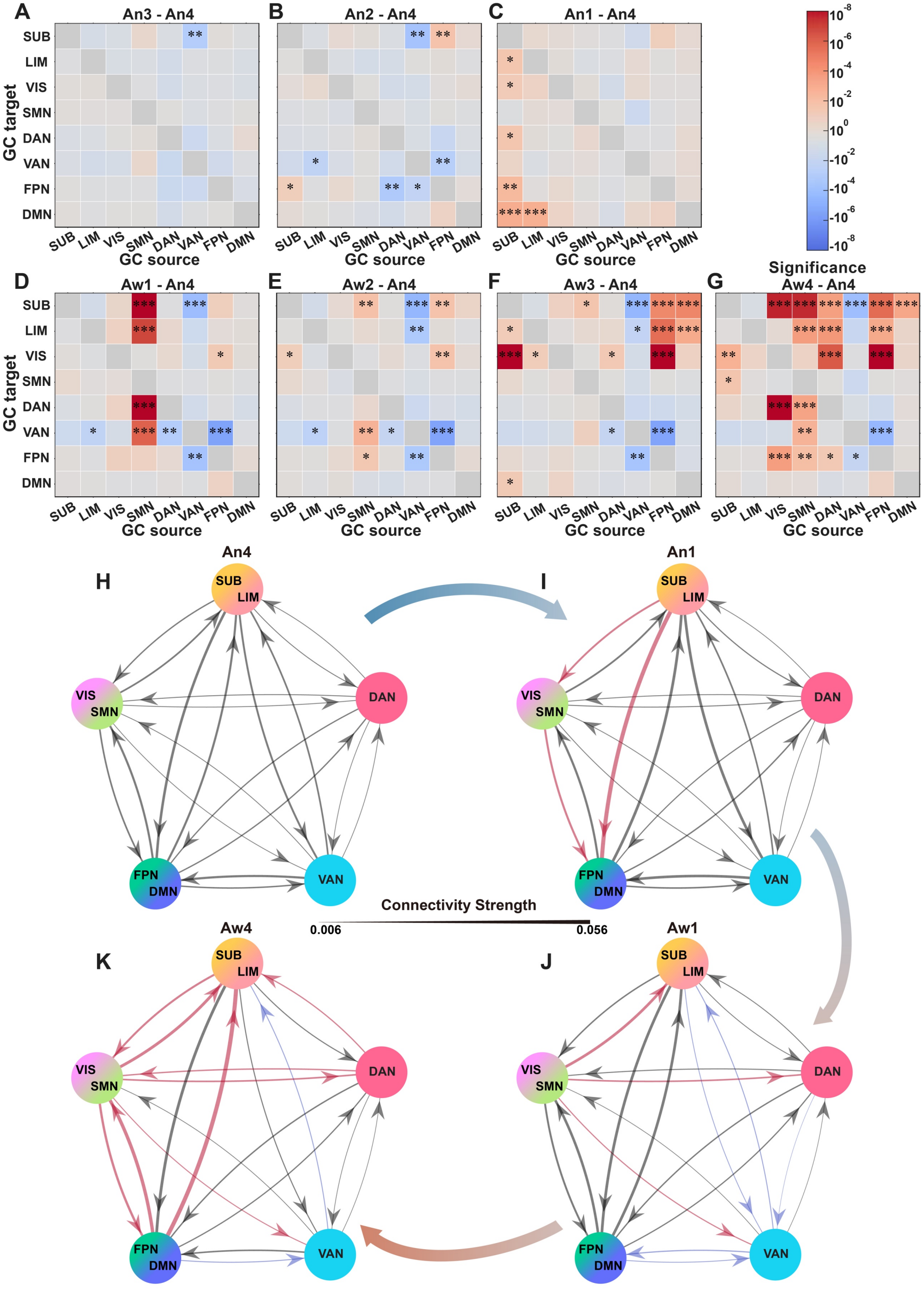
Changes in directed connectivity among functional networks and network subgroups from anesthesia to wakefulness. **(A-G)** Differences in directed connectivity matrices between An4 and other anesthesia substates (A-C) or awake substates (D-G). Red indicates positive differences relative to An4, and blue indicates negative differences. Color intensity indicates statistical significance: ∗, p < 0.05; ∗∗, p < 0.01; ∗∗∗, p < 0.001; LMM with FDR correction. **(H-K)** Directed connectivity among five network subgroups across four representative substates: (H) the earliest analyzed anesthetized substate (An4), (I) the late pre-transition anesthetized substate (An1), (J) the early post-transition awake substate (Aw1), and (K) the late awake substate (Aw4). Arrow thickness represents connectivity strength. Arrow color indicates significant differences relative to An4 (p < 0.05, LMM with FDR correction): red for significantly increased connectivity, blue for significantly decreased connectivity, and gray for no significant change.

After the transition, directed communication showed a different recovery pattern. At Aw1, increased outgoing GC strength was most evident from VIS and SMN (Aw1 vs. An4: VIS, p = 0.028; SMN, p < 0.001; Fig. 3C–D). Incoming GC strength into LIM and DAN was already elevated at Aw1 (Aw1 vs. An4: LIM, uncorrected p = 0.047; DAN, p = 0.036), while increases in SUB and VIS reached significance at Aw3, with all four networks showing elevated incoming GC strength at Aw4 (Aw4 vs. An4: all ps < 0.001). A similar delay was observed for outgoing GC strength from DAN, FPN, and DMN, which increased after the transition and reached significance at Aw3 or Aw4 (Aw4 vs. An4: DAN and FPN, ps < 0.001; DMN, p = 0.036). Difference matrices confirmed significant increases in directed connectivity from SMN to SUB, LIM, DAN, and VAN as early as Aw1, whereas significant increases in outgoing connectivity from FPN, DMN, and DAN emerged later in the post-transition period. VAN showed a distinct post-transition profile, with reduced incoming connectivity from several networks, as detailed in the *Supplementary Materials*. Together, these findings indicate that the post-transition profile differed from the An1 preparatory configuration and showed early increases in sensory-motor output followed by broader changes in attention-related and higher-order network communication.

To summarize these network-level patterns, we grouped the eight networks into functional subgroups: subcortical/limbic (SUB and LIM), primary sensory-motor (VIS and SMN), executive cognition (FPN and DMN), top-down attention (DAN), and bottom-up attention (VAN). This subgroup-level analysis recapitulated the main findings: a transient increase in SUB/LIM output to higher-order and primary sensory-motor networks at An1, followed by post-transition increases that were initially dominated by sensory-motor output and later involved attention and executive-control/default-mode networks (Fig. 4H-K). Detailed subgroup-level statistics are provided in *Supplementary Materials*.

### State-space trajectory and clustering analysis

Finally, to characterize the integrated recovery trajectory, we projected the combined DFA and directed-connectivity features into a common PCA-based state space. Using the group-level feature matrix derived from DFA exponents and directed connectivity, PCA revealed a structured, non-monotonic trajectory from anesthesia (An4–An1) to wakefulness (Aw1–Aw4). As shown in Fig. 5A, the trajectory did not follow a simple linear progression, but instead progressed through separable regions in low-dimensional state space. Notably, An1 occupied a distinct position between the anesthesia-dominated and wakefulness-dominated portions of the trajectory. To quantify this state-space organization, we performed k-means clustering based on the first three PCs, which partitioned the trajectory into four clusters. As shown in Fig. 5B, all sliding windows from An4-An2 were assigned to cluster 1, whereas 92.3% of An1 sliding windows were assigned to cluster 2. The only An1 sliding window that remained in cluster 1 was the first sliding window of this substate (Fig. 5A, blue arrow). After the transition, all sliding windows from Aw1 and Aw2 were assigned to cluster 3. Cluster 4 then accounted for 84.6% of windows in Aw3 and all windows in Aw4. Together, these results identify a distinct An1 preparatory configuration in the joint state space defined by DFA exponents and directed connectivity.

**Fig. 5.**
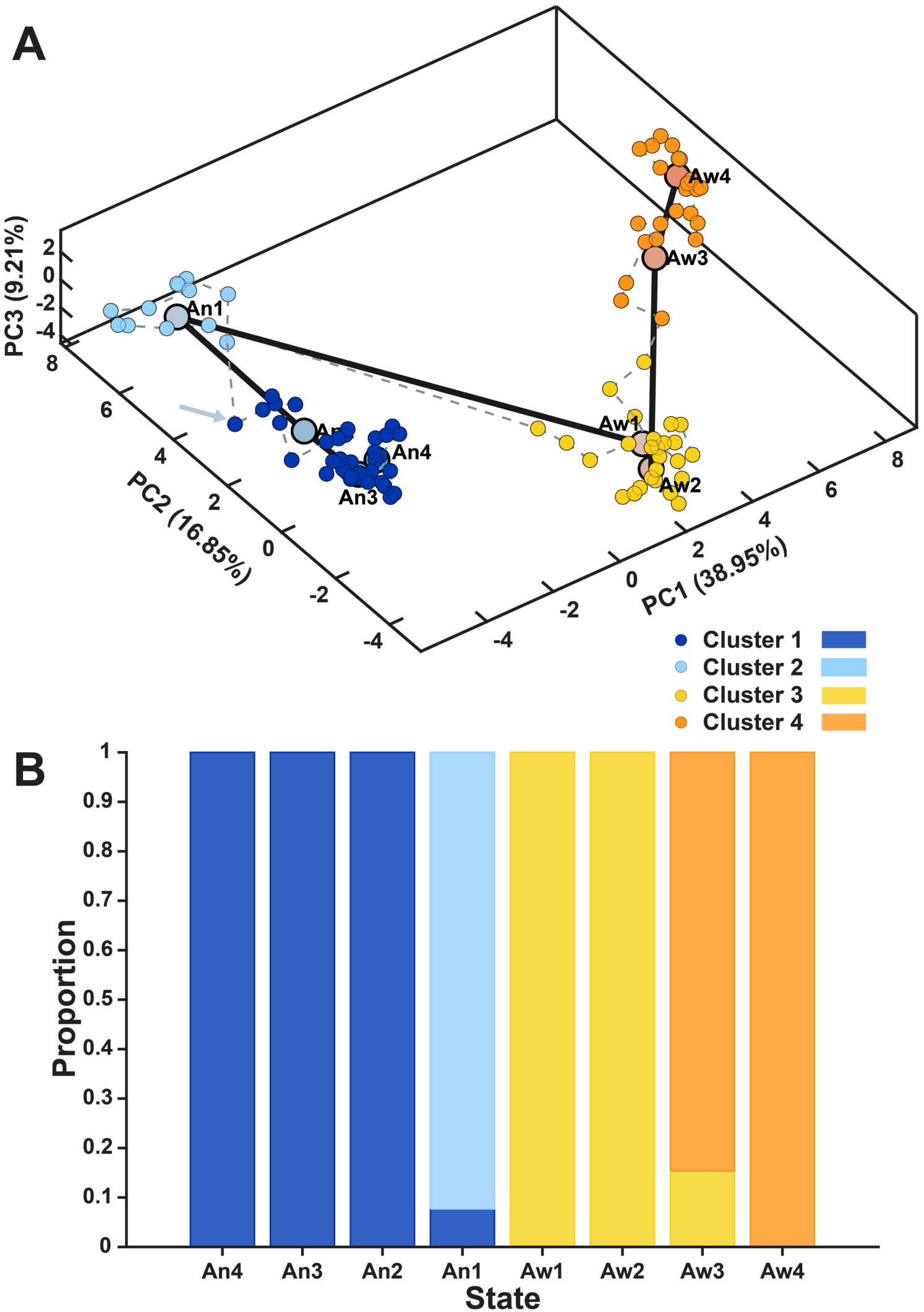
State-space trajectory and clustering from anesthesia to wakefulness. **(A)** Temporal trajectory from anesthesia (An4–An1) to wakefulness (Aw1–Aw4) in the space of the first three principal components derived from the principal component analysis (PCA) of DFA exponents and directed connectivity across the eight functional networks, together with k-means clustering results. Smaller dots represent group-level aligned time windows colored according to their assigned k-means clusters, whereas larger dots represent the centroids of the windows within each substate. The blue arrow indicates the only An1 window assigned to Cluster 1. **(B)** Distribution of cluster assignments across the eight substates.

## Discussion

Here, we combined avalanche-based criticality analysis, DFA, GC analysis, and PCA-based state-space trajectory analysis to characterize the temporal dynamics of ROC from anesthesia using sEEG recordings. Three main findings emerged. First, ROC involved a rapid shift in avalanche propagation from a propagation-suppressed, subcritical-like regime toward more sustained avalanche propagation, with the onset of this shift preceding behavioral responsiveness. Second, this transition was preceded by a preparatory process with a non-monotonic temporal profile. DFA revealed non-monotonic changes in LRTCs at the whole-brain level and across most networks, with exponents peaking before the transition and decreasing after the transition. GC further revealed a transient preparatory connectivity profile at An1, characterized by increased directed connectivity from SUB/LIM to FPN/DMN. State-space trajectory and clustering analyses integrating these features showed that An1 formed a distinct preparatory state between anesthesia and wakefulness. Third, recovery was not uniform across functional networks. Following the transition, directed inter-network communication recovered in a temporally ordered manner, with earlier recovery of sensory-motor output followed by attention-related and higher-order network output. Together, these findings suggest that ROC is organized as a staged neurodynamic process involving pre-awakening preparation, rapid avalanche-propagation reconfiguration, and sequential restoration of inter-network communication.

### Rapid criticality-related transition in avalanche propagation during ROC

Consistent with previous studies^29,30^, anesthesia was associated with reduced large-scale propagation dynamics and a shift toward a propagation-suppressed, subcritical-like regime relative to wakefulness. By tracking the branching ratio continuously across recovery, we extended these static comparisons and identified a rapid (∼ 40 s) avalanche-propagation transition during ROC. This timescale is shorter than the recovery intervals previously reported using spectral power^8^, spike rates^31^, phase synchronization strength^7^, integration-segregation differences^10^, or GC-based measures^5^, suggesting that avalanche propagation captures a particularly rapid component of neural reconfiguration during ROC.

Importantly, the onset of this avalanche-propagation shift preceded the time at which participants regained behavioral responsiveness to verbal commands. This temporal relationship suggests that ROC-related neural reconfiguration begins before overt behavioral recovery is detectable. Because the transition window was defined from the branching ratio, we interpret this result as evidence for a rapid increase in whole-brain excitability, reflected in a rapid enhancement of avalanche propagation during ROC. Within the criticality framework, this reconfiguration reflects a shift away from propagation-suppressed anesthetized dynamics toward a higher-excitability regime that may support behavioral recovery.

### Preparatory dynamics before the rapid transition to wakefulness

One of the central findings of the present study is that the rapid transition to wakefulness was preceded by a temporally confined preparatory state. This state differed from both an early manifestation of the anesthesia-wakefulness contrast^23^ and a gradual, monotonic modulation associated with decreasing anesthetic depth^32^. It was characterized by a discrete state-space configuration, transient modulation of LRTCs, and a distinct pattern of directed inter-network communication. Together, these findings suggest that ROC involves an organized pre-awakening reconfiguration before the rapid transition to behavioral recovery.

State-space trajectory and clustering analyses provided integrative evidence for this preparatory state. In the state space defined by DFA exponents and directed connectivity, An1 occupied a separable region between the anesthesia-dominated and wakefulness-dominated portions of the trajectory. Clustering analysis further showed that most An1 sliding windows were assigned to a separate cluster, whereas An4-An2 and post-transition awake substates occupied different clusters. Thus, An1 formed a discrete preparatory state immediately before the transition, rather than a gradual continuation of late anesthesia or an early manifestation of wakefulness. This interpretation is consistent with prior intracranial EEG evidence that emergence may pass through transient intermediate regimes, such as the sleep-like, evoked-response-defined phase reported after propofol cessation but before behavioral recovery^33^. A recent study using human intracranial recordings has also reported early reactivation of medial temporal neurons before behavioral responsiveness^34^. Our findings further reveal a distinct preparatory network state preceding the rapid transition in avalanche propagation, characterized by non-monotonic temporal correlations and transient directed communication from SUB/LIM to FPN/DMN.

DFA characterized the temporal-correlation component of this preparatory state. DFA has been widely used to quantify scale-free temporal structure in neural signals, usually interpreted in terms of LRTCs. Although LRTCs are often linked to critical dynamics, their relationship remains debated^35,36^. Previous anesthesia studies have reported heterogeneous changes in LRTCs, including both higher LRTCs and lower DFA exponents under anesthesia^9,37^. This variability is plausible because DFA estimates depend on the temporal organization of the analyzed signal component^29^, while anesthesia may differentially affect rhythmic power, amplitude-envelope fluctuations, and cross-frequency coupling^8,38–40^. In the present study, the key DFA result is not the net direction of the anesthesia-to-wakefulness contrast, but the presence of a transient pre-awakening modulation of temporal-correlation structure. This pattern was observed in the broadband analysis and in frequency-specific analyses, while frequency-specific analyses revealed related changes with variations across frequency bands.

Thus, the DFA results provide converging evidence for a preparatory reorganization of temporal-correlation structure before awakening.

GC analysis characterized the inter-network communication component of the preparatory state. Immediately before the transition, directed connectivity from SUB/LIM to FPN/DMN increased transiently, but this pattern was no longer evident immediately after the transition. This SUB/LIM-to-higher-order cortical communication suggests that subcortical and limbic systems may engage higher-order cortical networks during the preparatory period. This interpretation is consistent with neuroimaging evidence showing early involvement of subcortical and limbic regions during ROC^41^. Together, these observations support the view that emergence from anesthesia involves an organized transitional regime before behavioral awakening, rather than a simple monotonic reversal of unconsciousness.

The directionality of this preparatory communication pattern is biologically plausible. Prefrontal regions maintain reciprocal connections with multiple subcortical nuclei^42^, providing an anatomical substrate through which arousal-related subcortical systems can influence higher-order cortical networks. Functional studies have reported increased subcortical-cortical connectivity during ROC^6^ and altered subcortical activation/connectivity during emergence^43^. Causal evidence further supports a role for subcortical-frontal interactions: cholinergic stimulation of the prefrontal cortex can induce behavioral arousal^44^, medial prefrontal cortex inactivation delays recovery^45^, and thalamic stimulation in nonhuman primates can reverse propofol-induced unconsciousness by restoring organized frontoparietal and distributed functional dynamics^46^. Together with the present GC findings, this evidence suggests that transient SUB/LIM-to-higher-order communication may help overcome neural inertia and facilitate the transition from unconsciousness to consciousness. Future studies are needed to test this possibility.

The An1-specific configuration emerged against a background of declining anesthetic effects. After discontinuation of propofol, plasma and effect-site concentrations are expected to decline smoothly over the interval preceding behavioral recovery rather than fluctuate abruptly^47^. In contrast, the observed neural dynamics were temporally localized and non-monotonic, including the transient DFA modulation, the An1-specific directed-connectivity pattern, and the state-space separation of An1 from both earlier anesthesia and subsequent wakefulness. These features show that neural recovery followed a structured trajectory as anesthetic effects receded.

### Temporally ordered reorganization across functional networks

The network changes observed after the transition differed from those associated with the pre-awakening preparatory state. Directed-connectivity profiles separated into anesthetized and awake phases (Fig. S5), with increased inter-network communication after the transition to wakefulness. These findings are consistent with previous studies showing that anesthesia reduces large-scale functional integration, directed communication, and network efficiency compared with wakefulness^2–4,48–50^. However, our results further show that restoration of inter-network communication during ROC was not uniform across functional networks. State-space trajectory analysis supported this interpretation by showing that post-transition dynamics were temporally structured, progressing from an early awake phase represented by Aw1 to a later awake phase represented by Aw4.

Animal studies have shown that emergence from anesthesia is not a synchronous or simple reversal process, but can involve asynchronous and scale-free changes in cortical dynamics^22,23^. Because these recordings were often spatially restricted, however, how distributed functional networks reorganize during human ROC has remained unclear. Human neuroimaging studies have begun to address this issue. For example, Jang et al.^10^ reported recovery on the order of minutes, with unimodal sensory systems recovering earlier than transmodal and executive systems. These findings suggest that ROC follows a temporally ordered, hierarchical recovery process rather than a synchronous whole-brain transition.

Previous human studies have mainly aligned recovery dynamics to behavioral recovery. However, behavioral responsiveness is sampled intermittently and may lag behind ongoing neural changes, which can obscure the temporal ordering of network reorganization. Recent intracranial observations have also documented variability in neural and behavioral recovery trajectories ^51^. In the present study, by aligning participants to their branching-ratio change-point anchors, we established a common neural time axis that allowed us to resolve the temporal sequence of directed inter-network communication during ROC, revealing a fine-grained, hierarchical reorganization of brain networks.

Electrode implantation was determined solely by clinical requirements for epilepsy surgery, resulting in variable sampling of specific anatomical regions across participants. To mitigate the influence of this variability, we conducted analyses at the level of large-scale functional networks rather than individual anatomical regions. Further examination using the Yeo 17-network parcellation showed that contacts within LIM, FPN, and DMN were predominantly distributed in Limbic A, Control A and B, and Default A and B, respectively (Fig. S6 and Supplementary Table 1). Accordingly, the observed effects in these networks may primarily reflect the dynamics of their more extensively sampled subnetworks. The networks central to the main findings were represented in all participants, and participant-level variability was accounted for in the statistical analyses. Importantly, the principal network-level patterns were observed despite heterogeneous electrode coverage, supporting their consistency within the present cohort. Future studies with more systematic electrode coverage will help clarify the contributions of individual anatomical subdivisions to these recovery dynamics.

### Conclusions

Together, the present study provides a temporally resolved intracranial account of how large-scale brain dynamics reorganize during recovery of consciousness from anesthesia. Rather than reflecting a simple monotonic reversal of anesthesia, ROC appeared to unfold as a staged neurodynamic process: a pre-awakening preparatory phase preceded rapid avalanche-propagation reconfiguration, followed by temporally ordered restoration of directed inter-network communication. This preparatory phase was characterized by a distinct network organization that differed from both earlier anesthesia and subsequent wakefulness. These findings advance a staged neurodynamic framework for understanding how consciousness re-emerges from unconscious states, with potential relevance for future work on anesthesia recovery and disorders of consciousness.

## Data and code availability

- The data supporting the findings of this study are available from the lead contact upon reasonable request.
- The analysis code used in this study will be shared by the lead contact with qualified researchers upon request.
- Any additional information required to reanalyze the data reported in this study is available from the lead contact upon request.

## Acknowledgments

This study was supported by STI2030-Major Projects (Grant No. 2021ZD0204200), the National Natural Science Foundation of China (Grant No. 32500913), and the China Postdoctoral Science Foundation (Grant No. 2025M772793).

## Author contributions

Conceptualization and study design, H.L., Y.X., S.Y., H.H., and N.L.; methodology, H.L., Y.X., S.Y., and N.L.; investigation, S.Z., L.X., L.Z., and H.H.; formal analysis, H.L.; writing – original draft, H.L. and N.L.; writing – review & editing, all authors; supervision, H.H. and N.L.

