## Supplementary_Materials for "Recovery of Consciousness from Anesthesia through a Rapid Critical Transition Preceded by Neural Preparation"

### Supplementary Materials and Methods

#### Participants

Intracranial stereoelectroencephalography (sEEG) recordings were obtained from patients with epilepsy undergoing clinical monitoring for epilepsy surgery, enabling direct, high-resolution measurement of large-scale brain dynamics during recovery from general anesthesia (propofol). Continuous neural and behavioral data were collected over approximately 2 h per participant, spanning the period from anesthesia to full behavioral awakening. In total, seven patients (2 females; mean age: 27.3 ± 8.1 years) without detectable structural lesions contributed data to this study. Each participant was implanted with multiple depth electrodes (8-16 contacts per electrode; contact length: 2 mm; inter-contact spacing: 1.5 mm; outer diameter: 0.8 mm; Sinovation, Beijing), allowing broad sampling across cortical and subcortical regions. A total of 1,248 electrode contacts were implanted. All recordings were conducted at the Department of Neurosurgery, Second Affiliated Hospital of Nanchang University. Written informed consent was obtained from all participants (and from guardians for one minor participant), and the study was approved by the Ethics Committee of the Second Affiliated Hospital of Nanchang University.

#### Anesthetic protocol

All patients underwent endotracheal intubation under general anesthesia. Specifically, anesthesia was maintained using total intravenous anesthesia to minimize interference with electrophysiological recordings, with continuous infusion of propofol (4-8 $mg \cdot kg^{-1} \cdot h^{-1}$) and remifentanil (0.1-0.2 $\mu g \cdot kg^{-1} \cdot min^{-1}$). The average duration of anesthesia was comparable across participants, lasting approximately 210 min. Remifentanil has a short context-sensitive half-time of approximately 3-5 min[1], substantially shorter than that of propofol, which increases with infusion duration[2]. This rapid washout minimizes prolonged overlap of drug effects during emergence, making it unlikely that the observed recovery of consciousness (ROC) dynamics were primarily driven by persistent opioid effects.

All patients remained endotracheally intubated during the early recovery period and were under standardized post-anesthesia monitoring. Behavioral awakening was defined as the recovery of consistent, purposeful responses to verbal commands, in line with prior anesthesia and consciousness studies. Verbal command assessment was performed by trained clinical staff using simple, standardized instructions (e.g., eye opening, head nodding, or limb movement). A response was considered valid if the patient executed the instructed action with short latency and sufficient consistency to indicate purposeful behavior rather than reflexive movement. Patients who failed to respond reliably were reassessed. Assessments were conducted using an individualized, clinically guided interval rather than a rigid fixed schedule, allowing evaluation frequency to be adjusted according to each patient’s physiological state and observable signs of arousal. This approach is commonly adopted in clinical anesthesia practice and minimizes unnecessary stimulation while ensuring accurate identification of recovery.

#### sEEG recording

Electrode localization was achieved by co-registering pre-implantation magnetic resonance imaging (MRI) ($1 \times 1 \times 1$ $mm^3$) with post-implantation computed tomography (CT) ($0.49 \times 0.49 \times 1.25$ $mm^3$) scans. The MRI was first aligned to the anterior commissure-posterior commissure coordinate system using the FieldTrip toolbox (https://www.fieldtriptoolbox.org)[3], followed by cortical surface extraction with FreeSurfer (https://surfer.nmr.mgh.harvard.edu)[4]. CT and MRI scans were then co-registered and aligned to Montreal Neurological Institute (MNI) space using the Brainstorm toolbox (http://neuroimage.usc.edu/brainstorm)[5]. The electrode contact coordinates in MNI space were mapped to the Brainnetome Atlas (http://atlas.brainnetome.org)[6], and visually inspected (Fig. 1A) using the BrainNet Viewer toolbox (https://www.nitrc.org/projects/bnv)[7]. Each electrode contact was represented as a 3 mm sphere and assigned a region label according to the atlas. After rejecting contacts with artifacts or epileptiform activity, which were identified through manual inspection, in total, 827 gray matter contacts from seven participants were classified into eight networks: the Yeo 7-network parcellation[8], which includes the visual (VIS), somatomotor (SMN), dorsal attention (DAN), ventral attention (VAN), limbic (LIM), frontoparietal control (FPN), and default mode (DMN) networks, with an additional subcortical (SUB) network (Fig. 1B). Given the heterogeneous electrode coverage across participants, we further examined the distribution of recording contacts within each functional network using the finer-grained Yeo 17-network parcellation (Fig. S6). Network-level contact counts and participant coverage, together with subnetwork-level distributions, are provided in Table 1 and Supplementary Table 1.

#### sEEG data acquisition and preprocessing

sEEG signals were acquired with a Nihon Kohden recording system (256-channel amplifier, model EEG-1200C) at a sampling rate of 2,000 Hz, with an analog filter range of 0.08-600 Hz. Preprocessing was performed using the FieldTrip toolbox and custom MATLAB scripts. Raw data were resampled to 250 Hz, and a ±900-s period centered on the awakening time, defined by response to verbal commands, was extracted (Fig. 1E). Notch filters were applied at 50 Hz and its harmonics to all data using a finite impulse response (FIR) filter to mitigate power line interference. Data used for Granger causality (GC) analysis were not band-pass filtered, following recommendations for the multivariate Granger causality (MVGC) toolbox, because such pre-filtering may compromise vector autoregressive (VAR) model estimation and statistical inference and is not a valid approach for estimating band-limited GC[9]. For all other analyses, data were band-pass filtered between 0.1 and 100 Hz using an FIR filter. Common average referencing was applied across all retained non-artifactual gray-matter contacts within each participant using the ft_preprocessing.m function in the FieldTrip toolbox. The preprocessed data were segmented into consecutive sliding windows with a 60-s width and 5-s step, resulting in a series of epochs for further analysis (Fig. 1F).

Because behavioral assessments were intermittent and may lag behind neural changes, subsequent analyses were aligned to the participant-specific change-point anchor in the branching ratio (see the details below). For the group-level analysis, data from different participants were aligned to the sliding window corresponding to the participant-specific change-point anchor in the branching ratio (see below), which was defined as t = 0. Following alignment to the participant-specific change-point anchor (t = 0), the anesthetized (−270 to −30 s) and awake (30 to 270 s) periods were each divided into four consecutive, 60-s windows, defining four anesthetized substates (An4–An1) and four awake substates (Aw1–Aw4), respectively. For statistical analyses, each 60-s substate window was further divided into eight 7.5-s subwindows, providing repeated measurements that captured temporal variability within each substate. To characterize the continuous recovery trajectory, detrended fluctuation analysis (DFA) and GC were also calculated using 60-s sliding windows with a 5-s step, indexed relative to the change-point anchor. All sliding windows within the anesthetized and awake periods were retained for principal component analysis (PCA)-based state-space analysis.

#### Signal discretization and neuronal avalanche definition

We employed a neuronal avalanche framework to examine changes in whole-brain gray matter dynamics from anesthesia to wakefulness. The sEEG signal was discretized using a time-bin length of 4 ms, corresponding to the sampling interval after resampling. Both positive and negative peaks were considered[10]. For each 60-s sliding window per participant, the signal from each contact was z-scored [subtracting the mean and dividing by the standard deviation (SD)], then binarized: values exceeding a set threshold were marked as 1 (events), while all others were marked as 0 (Fig. 1C). A time-bin containing at least one event was classified as active. Neuronal avalanches were defined as sequences of consecutive active time-bins, bounded before and after by at least one inactive time-bin (Fig. 1D). For each avalanche, the total number of events was defined as its size, and the number of time-bins as its lifetime. Following previous studies[11,12], we characterized the distributions of avalanche size and lifetime by fitting power-law functions:

$$P\,(S) = S^{\alpha} \qquad Eq.\,1$$

$$P\,(T) = T^{\beta} \qquad Eq.\,2$$

where $\alpha$ and $\beta$ are the exponents for avalanche size and lifetime, respectively. Distributions were fitted at the participant level using maximum likelihood estimation.

In addition, to ensure that the power-law model provides an appropriate fit for our data, we introduced an alternative exponential model and compared the goodness-of-fit of the power-law versus exponential distributions for the real data using a log-likelihood ratio (LLR) test[12] (Fig. S1B).

To confirm that neuronal avalanche dynamics captured unique properties of macroscopic brain activity, we generated phase-shuffled surrogate data, which preserve the spectral properties of each signal while randomizing phase structure, and examined whether these surrogate time series exhibited the same preference for a power-law distribution as the real data[12] (Fig. S1C).

Given the variability in the number of contacts across participants, we selected an appropriate threshold for each participant. According to previous studies[13,14], avalanche metrics in the awake state typically approximate the theoretical value, reflecting a near-critical regime. Thus, the stable awake period was used as an internal reference for participant-specific threshold calibration, with the threshold for binarization optimized based on the avalanche lifetime exponent for each participant. Specifically, thresholds were incremented from 0.1 to 3.5 in steps of 0.1, and the threshold that yielded an avalanche lifetime exponent closest to the theoretical value of -2[15] during the awake period (300-600 s after awakening) was selected (Fig. S1A). This time window was chosen because it is distant from state transitions, minimizing the influence of peri-transition dynamics. To assess the robustness of the threshold selection, we also evaluated thresholds ±0.5 around the selected value (Fig. S1D).

To further evaluate the whole-brain criticality, we calculated the branching ratio, which reflects the propagation of neuronal activity. In a critical system, the branching ratio approaches 1[11]. Values greater than 1 indicate a supercritical state, while values less than 1 indicate a subcritical state. In the present study, the branching ratio was calculated by averaging the ratio of event counts in each time bin to those in its immediately preceding active bin in each 60-s sliding window:

$$Branching\ ratio = \frac{1}{N}\sum_{i=1}^{N}\frac{n_i^*}{n_i} \qquad Eq.3$$

where $n_i$ is the number of events in a given active time-bin $i$, $n_i^*$ is the number of events in the subsequent time-bin, and $N$ is the total number of active time-bins.

We observed rapid changes in the branching ratio during state transitions. To obtain participant-specific temporal anchors for alignment, we detected change-point anchors in the time course of the branching ratio using the findchangepts.m function from the MATLAB Signal Processing Toolbox. For each participant, the change-point anchor was identified within a ±120 s period centered on behavioral awakening.

#### DFA

To characterize the temporal evolution of long-range temporal correlations (LRTCs) across functional networks during ROC, we performed DFA at the single-contact level. DFA quantifies scale-free temporal structure by estimating how detrended fluctuations in the amplitude modulation of neural activity scale with window size[16]. The resulting DFA exponent reflects the temporal-correlation structure of the signal: values around 0.5 indicate temporally uncorrelated fluctuations, values between 0.5 and 1 indicate LRTCs, and larger values within this range reflect stronger temporal correlations and greater temporal predictability[17,18].

Because Hilbert transform-based envelope estimation is most appropriate for narrowband signals, the 0.1-100 Hz broadband signal was first decomposed into six canonical frequency bands. This band-wise decomposition also minimizes the risk that high-amplitude lowfrequency components disproportionately bias envelope estimation and subsequent analyses. Specifically, the signal was filtered into delta (0.5-4 Hz), theta (4-8 Hz), alpha (8-12 Hz), beta (12-30 Hz), gamma (30-45 Hz), and high-gamma (45-100 Hz) bands. For each band, and for each contact within each analysis window, we computed the signal envelope by taking the absolute value of the analytic signal returned by hilbert.m in MATLAB. We then derived the signal profile $Y(i)$ by subtracting the mean of the envelope and calculating its cumulative sum:

$$Y(i) = \sum_{k=1}^{i} [x\,(k) - \overline{x}] \qquad Eq.4$$

where $\overline{x}$ is the mean of the envelope, and $k$ and $i$ are the time indices. We then defined a series of window lengths $Ls$, spaced evenly on a logarithmic scale. For each window length $L$ in $Ls$, $Y(i)$ was divided into overlapping segments of length $L$ with 50% overlap, and linear detrending was applied to each segment to obtain the detrended signal profile $Y_d\,(i)$. The fluctuation function $F\,(L)$ for each window length $L$ was defined as the average root mean square of $Y_d\,(i)$ :

$$F\,(L) = \sqrt{\frac{1}{N}\sum_{k=1}^{N} Y_d\,(k)^2} \qquad Eq.5$$

All values of $F\,(L)$ and $L$ were log-transformed and plotted in log-log coordinates. A linear trend was then fitted to the relationship between $\log\,(F\,(L))$ and $\log\,(L)$ using the least squares method, within the range where the data exhibited a linear relationship (gray areas in Fig. S7). The slope of this fitted line was taken as the DFA exponent. This analysis was performed for each contact in each participant. To obtain repeated network-level estimates for statistical comparisons while capturing within-participant variability associated with electrode sampling, contacts within each region of interest (ROI) were randomly divided into two approximately equal subsets, maintaining comparable anatomical coverage across subsets. The same subsets were used for DFA and GC analyses. For each participant and subset, DFA exponents were averaged across contacts within each network for each frequency band.

#### GC analysis

To assess directed connectivity among functional networks during brain-state transitions, we conducted GC analysis. GC evaluates whether the past activity of a source signal improves the prediction of a target signal by comparing two autoregressive models: a full model incorporating the past activity of both signals and a reduced model excluding the source signal. GC is quantified based on the prediction errors of these models. For each participant, signals from contacts within each functional network were averaged separately for the two contact subsets defined above, yielding two sets of network-level signals and reducing the dimensionality of the analysis. Frequency-domain GC was estimated separately for each set using the MVGC toolbox (https://github.com/lcbarnett/MVGC1)[9]. Each set comprised up to eight nodes corresponding to the eight functional networks, depending on electrode availability. The MVGC toolbox applies a VAR approach to the data. Model order was determined using the Akaike Information Criterion, with a maximum order set to 25. VAR parameters were estimated for both the full and reduced models, and GC was quantified based on the covariance of the residuals.

Frequency-domain GC was integrated over 0.1-100 Hz using smvgc_to_mvgc.m to obtain band-limited GC values[19]. For each participant, GC was estimated for each network pair in each analysis window. To assess the statistical significance of directed connectivity, we generated a surrogate distribution of GC values for each directed network pair in each sliding window using 200 permutations and determined the corresponding 95% significance threshold. For each directed network pair, observed GC values were compared with their corresponding permutation-derived thresholds across the −600 to +600 s interval using a Wilcoxon test. For connections that met this significance criterion, the original GC values were retained across all time windows. Then, for each substate, group-level GC values were extracted and organized into a directed connectivity matrix (Fig. S8).

To summarize directed interactions among networks, we calculated outgoing and incoming GC strength as graph-theoretic summaries of the GC results from each window for each participant. The outgoing GC strength of a node was defined as the sum of directed connectivity strengths from that node to all other nodes, while the incoming GC strength was defined as the sum of directed connectivity strengths from all other nodes to that node[20].

For a given node $i$, the outgoing GC strength $K_i^{out}$ can be calculated from the network adjacency matrix $a_{ij}$ as follows:

$$K_i^{out} = \sum_{j \neq i}^{N} a_{ij} \qquad Eq. 6$$

where $N$ is the number of network nodes.

The incoming GC strength $K_i^{in}$ is given by:

$$K_i^{in} = \sum_{j \neq i}^{N} a_{ji} \qquad Eq. 7$$

Finally, based on the similarities observed across results from the eight functional networks, we grouped them into five subgroups (Table 1). GC values were then summed according to these subgroups. For example, GC values from the SUB and LIM to the FPN and DMN were combined and labeled as “connectivity from SUB/LIM to FPN/DMN” (representing connectivity from the subcortical/limbic subgroup to the executive cognition subgroup).

To assess changes across states, we calculated the difference in GC as well as outgoing and incoming GC strength between the initial substate (An4) and subsequent substates, and performed group-level statistical analyses, resulting in GC difference matrices.

#### PCA-based state-space trajectory and k-means clustering

To characterize the integrated recovery trajectory from anesthesia to wakefulness, we constructed a group-level feature matrix using aligned 60-s sliding windows as the basic analytical units. For each sliding window, we concatenated the DFA exponents averaged across the six frequency bands for each of the eight functional networks with the directed connectivity strengths between all network pairs, both computed using the full set of available contacts, yielding 64 features in total, including 8 DFA features and 56 off-diagonal directed connectivity features. Directed connectivity values were first z-scored within each participant and each directed edge across all aligned sliding windows. The z-scored directed-connectivity features and the DFA features were then averaged across participants with available data for each feature at each aligned sliding window, without imputing missing values, to form a group-level window-by-feature matrix. Before PCA, each feature column of this matrix was z-scored across aligned sliding windows, thereby placing DFA and directed-connectivity features on a comparable scale for dimensionality reduction. The first three principal components (PCs; PC1-PC3) were retained for visualization and subsequent clustering.

K-means clustering was performed on the first three PCA scores using squared Euclidean distance, with 100 random initializations and a maximum of 1000 iterations. Cluster labels were reordered according to the positions of cluster centroids along PC1 to facilitate interpretation. The number of clusters (K) was determined by comparing solutions with $K = 2$-$8$ using the silhouette coefficient, Calinski-Harabasz index, Davies-Bouldin index, and Dunn index. Higher values of the silhouette coefficient, Calinski-Harabasz index, and Dunn index, together with a lower Davies-Bouldin index, indicate better separation and greater within-cluster compactness. Based on these criteria, $K = 4$ was selected (Fig. S9). Finally, to summarize the trajectory at the substate level, aligned sliding windows were grouped according to their corresponding substates. The centroids of each substate were computed in PCA space, and the proportion of sliding windows assigned to each cluster was calculated for each substate.

#### Statistical analysis

Data are presented as mean ± SD in the main text. For the branching ratio, we calculated the slope of the curve (after spline smoothing with a parameter of 0.1) for each participant and conducted a group-level cluster-based permutation test ($\alpha = 0.05$, cluster $\alpha = 0.05$, based on cluster size) to identify periods during which the slope distribution was significantly greater than zero. For other statistical analyses, we used IBM SPSS Statistics (Version 27) to construct linear mixed-effects models (LMMs) to test for significant differences in avalanche characteristics, DFA exponent, and GC-related connectivity metrics between An4 and other substates, as well as between Aw1 and An1. Substate was included as a fixed effect, with participant modeled as a random intercept. Measurements from subwindows and contact subsets were treated as repeated observations nested within participants. For broadband summary DFA analyses, frequency band and its interaction with substate were also included as fixed effects. For multiple comparisons, we applied false discovery rate (FDR) correction ($\alpha = 0.05$) to control for false positives, unless otherwise specified.

### Supplementary Results

#### Robustness and validation of neuronal avalanche analysis

To verify that the power-law model provided an appropriate fit, we compared it against an alternative exponential model using the LLR. The LLR systematically favored the power-law distribution (LLRs $> 0$, ps $< 0.001$; Fig. S1B), supporting the power-law model over the exponential alternative. Importantly, this power-law relationship, which depends on whole-brain network interactions, was disrupted by shuffling the data (LLRs $< 0$, ps $< 0.001$; Fig. S1C). These results confirm that the observed critical characteristics reflect genuine neural dynamics and were unlikely to be attributable to random processes or fitting artifacts. We varied the selected threshold by $\pm 0.5$ and observed similar branching ratio patterns across different thresholds (Fig. S1D).

#### GC analysis at the network level for the VAN

The VAN showed a distinct trajectory from the other networks. Both incoming and outgoing GC strength decreased before and after the transition (Fig. 3F&N). Difference matrices showed that directed connectivity from VAN to SUB and FPN and from FPN to VAN was consistently reduced from An2 through Aw4, except during the pre-transition substate An1; after the transition, these reductions extended to connectivity between LIM and VAN (Fig. 4). Thus, the recovery trajectory of VAN differed from the predominantly increasing connectivity profiles observed in other networks. Because electrode coverage of VAN was limited to three participants, these findings should be interpreted with caution.

#### GC analysis at the subgroup level

To summarize the network-level organization of these directed-connectivity changes, we further quantified connectivity among the five subgroups (Fig. 4H–K; for details, see Fig. S10). As shown in Fig. 4I, just before the transition (An1), the most pronounced changes were significant increases in directed connectivity from SUB/LIM to VIS/SMN ($p = 0.007$) and from both subgroups to FPN/DMN (SUB/LIM, $p < 0.001$; VIS/SMN, $p = 0.045$) (Fig. 4I). These increases were no longer significant immediately after the transition (Aw1, Fig. 4J), and directed connectivity from SUB/LIM to FPN/DMN showed no further significant increase even through Aw4 (Fig. 4K). These results support the presence of a preparatory state during ROC. Early after the transition (Fig. 4J), VIS/SMN was the main source of outgoing directed connectivity, with significant increases in directed connectivity to SUB/LIM ($p < 0.001$), DAN ($p < 0.001$), and VAN ($p = 0.004$), while its output to FPN/DMN did not differ significantly from that at An4. Later in the post-transition period (Fig. 4K), directed connectivity from

FPN/DMN to SUB/LIM ($p < 0.001$) and VIS/SMN ($p < 0.001$) recovered, and directed connectivity from DAN to SUB/LIM ($p < 0.001$) and VIS/SMN ($p < 0.001$) increased significantly. In contrast, VAN exhibited decreased outgoing connectivity to SUB/LIM ($p < 0.001$), as well as decreased incoming connectivity from FPN/DMN ($p = 0.016$). Thus, the recovery process was characterized by a transient increase in directed connectivity from SUB/LIM to FPN/DMN, followed by a sequential restoration of directed communication that began with sensory-motor networks and extended to attention and executive-control/default-mode networks.

**Supplementary Table 1. Distribution of sEEG recording sites across Subcortical and Yeo-7/Yeo-17 functional networks.**

| 8-network grouping | 18-network grouping | Number of Recording Sites | Site proportion within network | Total network sites | Number of participants |
| --- | --- | --- | --- | --- | --- |
| **Subcortical Network (SUB)** | Subcortical | 55 | 100.00% | 55 | 7 |
| **Limbic Network (LIM)** | Limbic A | 63 | 86.30% | 73 | 6 |
| | Limbic B | 6 | 8.22% | | |
| | Default C | 4 | 5.48% | | |
| **Visual Network (VIS)** | Visual peripheral | 78 | 26.71% | 292 | 7 |
| | Visual central | 131 | 44.86% | | |
| | Dorsal attention A | 62 | 21.23% | | |
| | Default C | 21 | 7.19% | | |
| **Somatomotor Network (SMN)** | Somatomotor A | 11 | 23.40% | 47 | 5 |
| | Somatomotor B | 33 | 70.21% | | |
| | Default D | 3 | 6.38% | | |
| **Dorsal Attention Network (DAN)** | Dorsal attention A | 59 | 49.17% | 120 | 6 |
| | Dorsal attention B | 44 | 36.67% | | |
| | Control A | 9 | 7.50% | | |
| | Default D | 8 | 6.67% | | |
| **Ventral Attention Network (VAN)** | Ventral attention A | 12 | 75.00% | 16 | 3 |
| | Ventral attention B | 3 | 18.75% | | |
| | Default D | 1 | 6.25% | | |
| **Frontoparietal Control Network (FPN)** | Ventral attention B | 2 | 2.82% | 71 | 7 |
| | Control C | 7 | 9.86% | | |
| | Control A | 18 | 25.35% | | |
| | Control B | 44 | 61.97% | | |
| **Default Mode Network (DMN)** | Default D | 23 | 15.03% | 153 | 7 |
| | Default C | 2 | 1.31% | | |
| | Default A | 28 | 18.30% | | |
| | Default B | 100 | 65.36% | | |

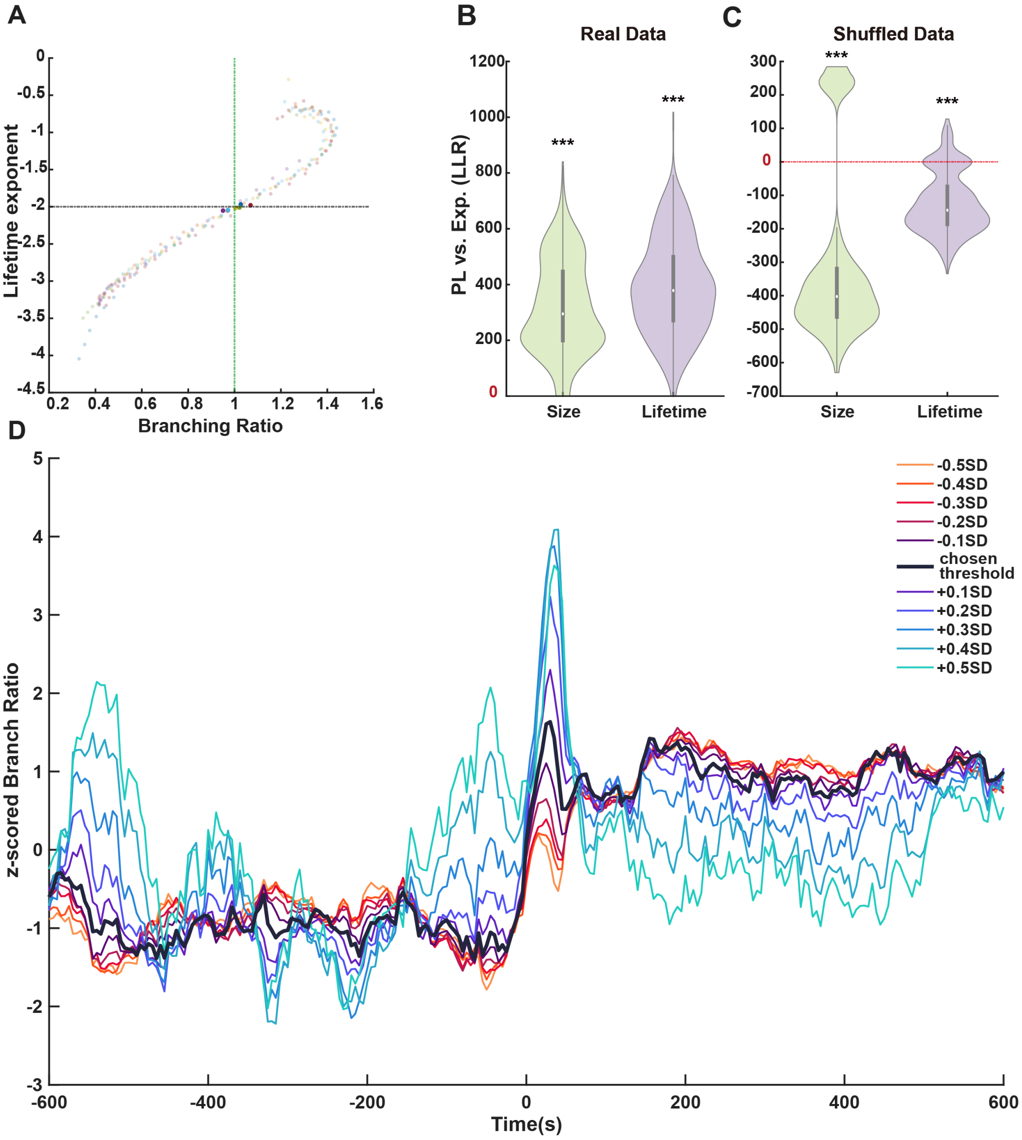


**Fig. S1. Threshold selection, robustness and validation of neuronal avalanche dynamics.**

**(A)** Threshold selection procedure, with thresholds incremented from 0.1 to 3.5 in steps of 0.1. Participant-specific thresholds were selected where avalanche lifetime exponents were closest to –2 (gray dashed line), yielding branching ratios approaching 1 (green dashed line). Solid dots around the intersection of gray and green dashed lines represent results from individual participants at the chosen threshold, each indicated by a distinct color. **(B-C)** Log-likelihood ratios (LLRs) comparing power-law and exponential fits for neuronal avalanche size (green) and lifetime (purple) in real data (B) and phase-shuffled data (C). LLR $> 0$ indicates a preference for the power-law distribution, LLR $< 0$ indicates a preference for the exponential distribution, and a non-significant LLR test indicates no significant preference (p-value of LLR test $> 0.05$). ***, $p < 0.001$; linear mixed-effects model (LMM). **(D)** Group-level z-scored branching ratios were computed across a range of binarization thresholds ($\pm 0.5$ around each participant’s selected value) to evaluate the robustness of threshold selection. Data were aligned to participant-specific change-point anchors ($t = 0$).

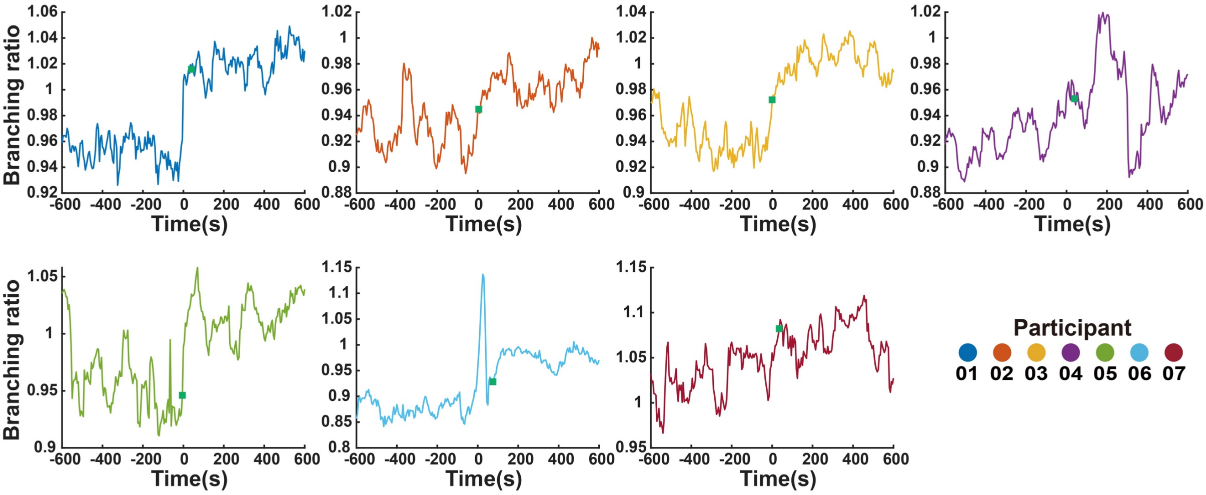


**Fig. S2. Participant-level branching ratios.**

Participant-level branching ratios aligned to each participant’s change-point anchor ($t = 0$). Different colors denote different participants. Green squares indicate the timing of behavioral awakening for each participant, corresponding to the green window in Fig. 1F.

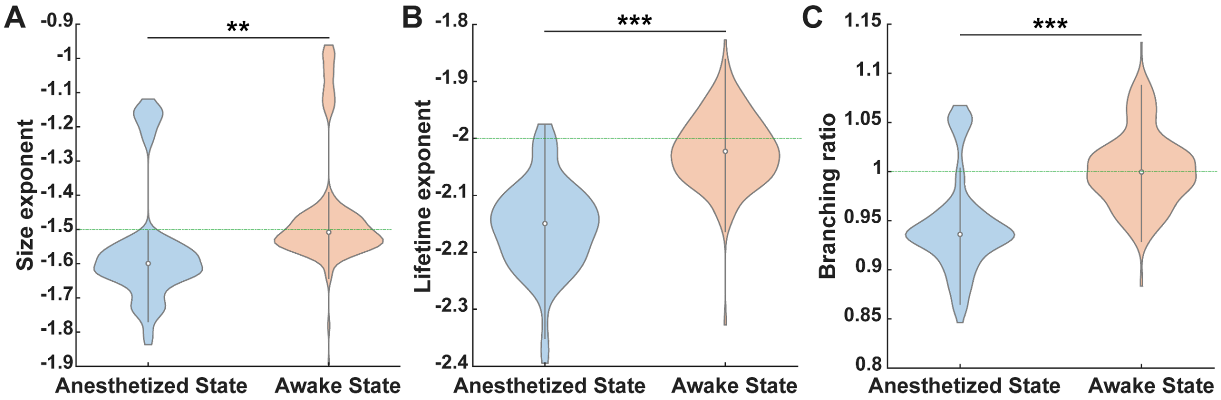


**Fig. S3. Avalanche exponents and branching ratios during anesthetized and awake states.**

**(A-C)** Avalanche size exponent **(A)**, lifetime exponent **(B)**, and branching ratios **(C)** across anesthetized substates (An4–An1) and awake substates (Aw1–Aw4). Green dashed lines denote the theoretical value at criticality. ∗∗, $p < 0.01$; ∗∗∗, $p < 0.001$; linear mixed-effects model (LMM).

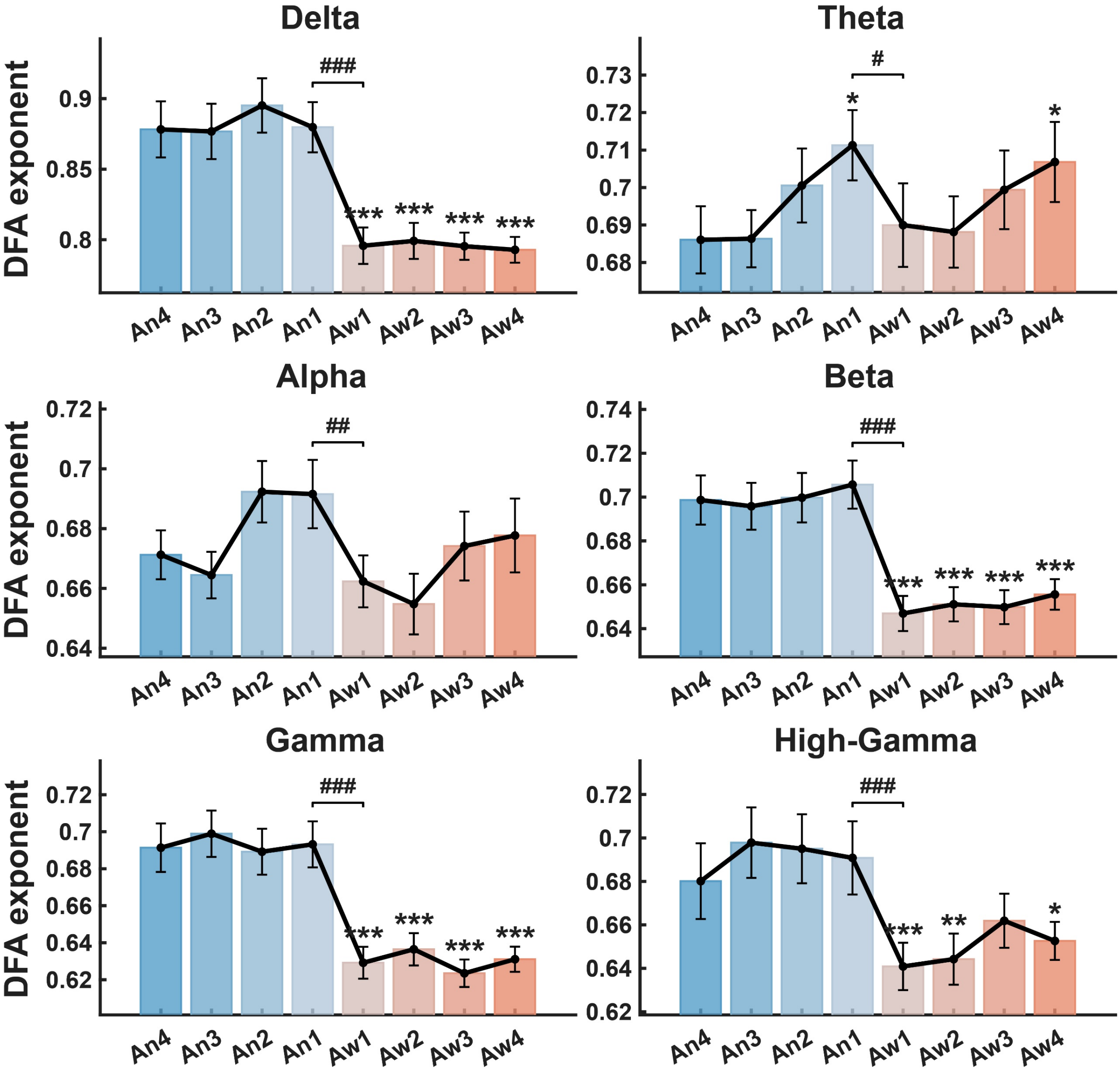


**Fig. S4. Whole-brain detrended fluctuation analysis (DFA) exponents across frequency bands from anesthesia to wakefulness.**

DFA exponents at the whole-brain level from anesthesia to wakefulness across delta (0.5–4 Hz), theta (4–8 Hz), alpha (8–12 Hz), beta (12–30 Hz), gamma (30–45 Hz), and high-gamma (45–100 Hz) bands. Blue bars indicate anesthesia substates (An4–An1) and red bars indicate awake substates (Aw1–Aw4). Asterisks indicate comparisons with An4 (*, $p < 0.05$; **, $p < 0.01$; ***, $p < 0.001$); number signs indicate the An1–Aw1 comparison ($^{\#}$, $p < 0.05$; $^{\#\#}$, $p < 0.01$; $^{\#\#\#}$, $p < 0.001$); LMM with false discovery rate (FDR) correction. Error bars represent the standard error of the mean (SEM).

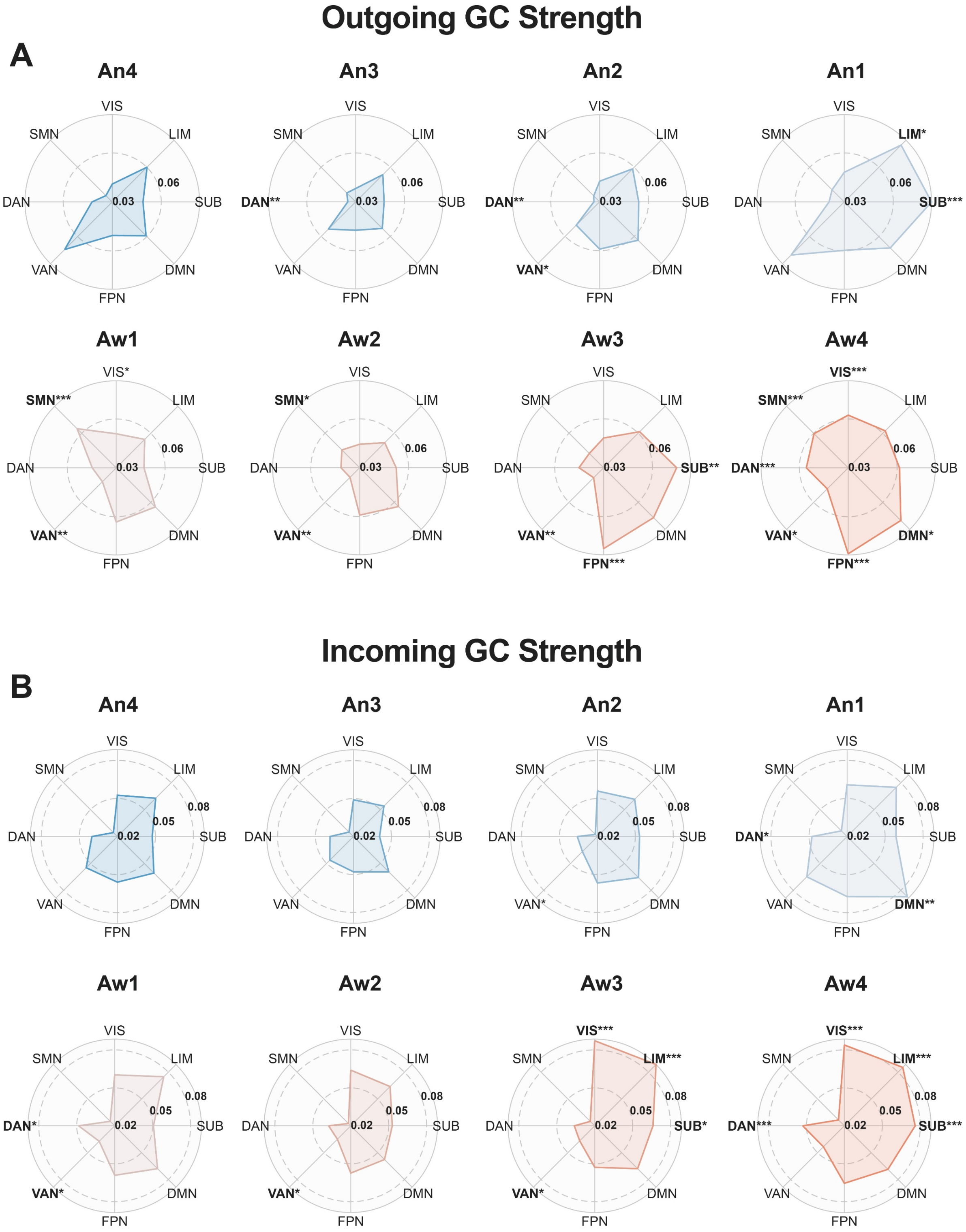


**Fig. S5. Outgoing and incoming Granger causality (GC) strength across functional networks from anesthesia to wakefulness.**

**(A, B)** Outgoing GC strength **(A)** and incoming GC strength **(B)** of eight functional networks across anesthetized substates (An4–An1, blue) and awake substates (Aw1–Aw4, red). All substates following An4 were statistically compared with An4. ∗, $p < 0.05$; ∗∗, $p < 0.01$; ∗∗∗, $p < 0.001$; LMM with FDR correction.

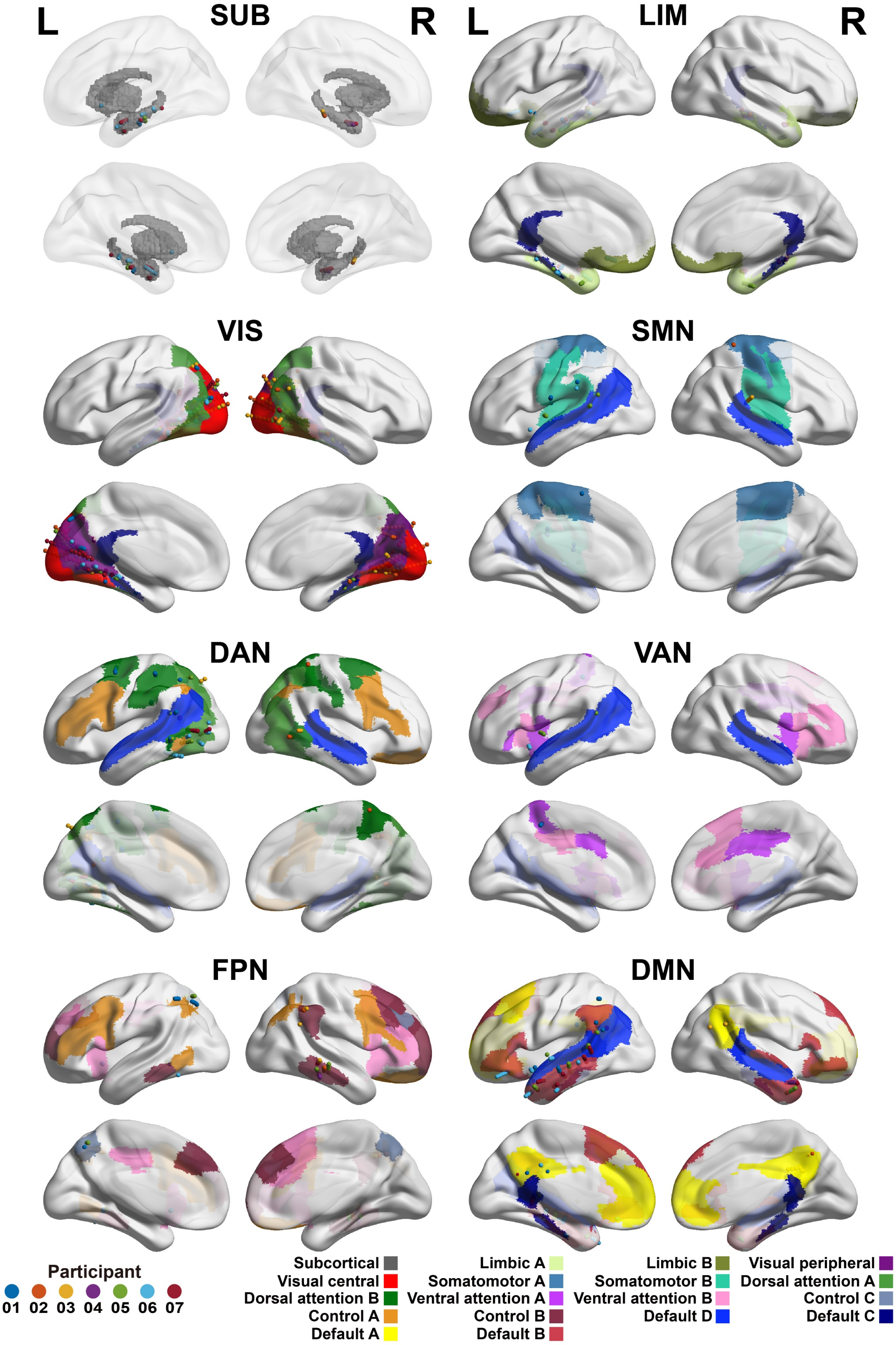


**Fig. S6. Distribution of electrode contacts across all participants relative to the Yeo 17-network parcellation.**

Each panel corresponds to one of the eight networks used in the main analysis. Each sphere represents an electrode contact, with sphere colors indicating participants. Subcortical regions are shown as voxel blocks, and the cortical surface is colored by Yeo 17 subnetwork. Only subnetworks containing at least one contact in the corresponding panel are displayed.

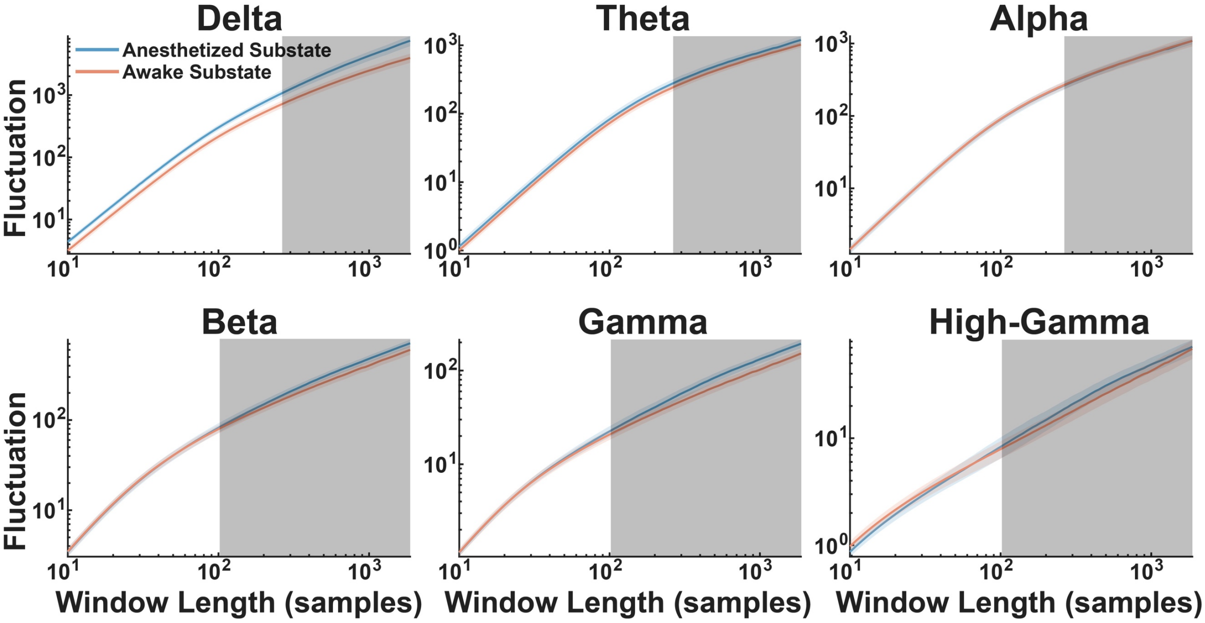


**Fig. S7. Detrended fluctuation analysis (DFA) fluctuation functions across frequency bands in 7.5-s subwindows.**

DFA fluctuation functions, $F(L)$, were estimated in double-logarithmic coordinates across six frequency bands: delta (0.5–4 Hz), theta (4–8 Hz), alpha (8–12 Hz), beta (12–30 Hz), gamma (30–45 Hz), and high-gamma (45–100 Hz). DFA exponents were estimated from linear fits within the fitting range marked in gray, which was selected to minimize filter-related artifacts.

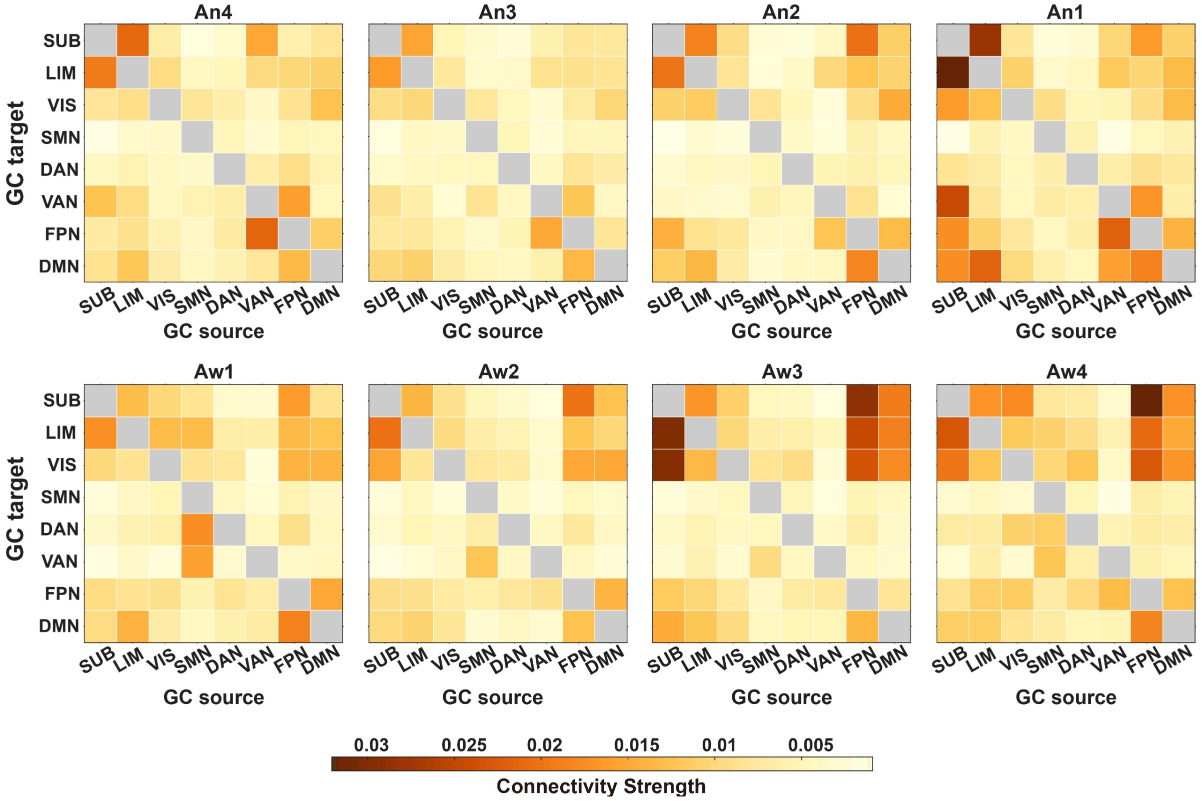



**Fig. S8. Directed connectivity among functional networks from anesthesia to wakefulness.**

Directed connectivity matrices among the eight functional networks across anesthetized and awake substates (An4–Aw4).

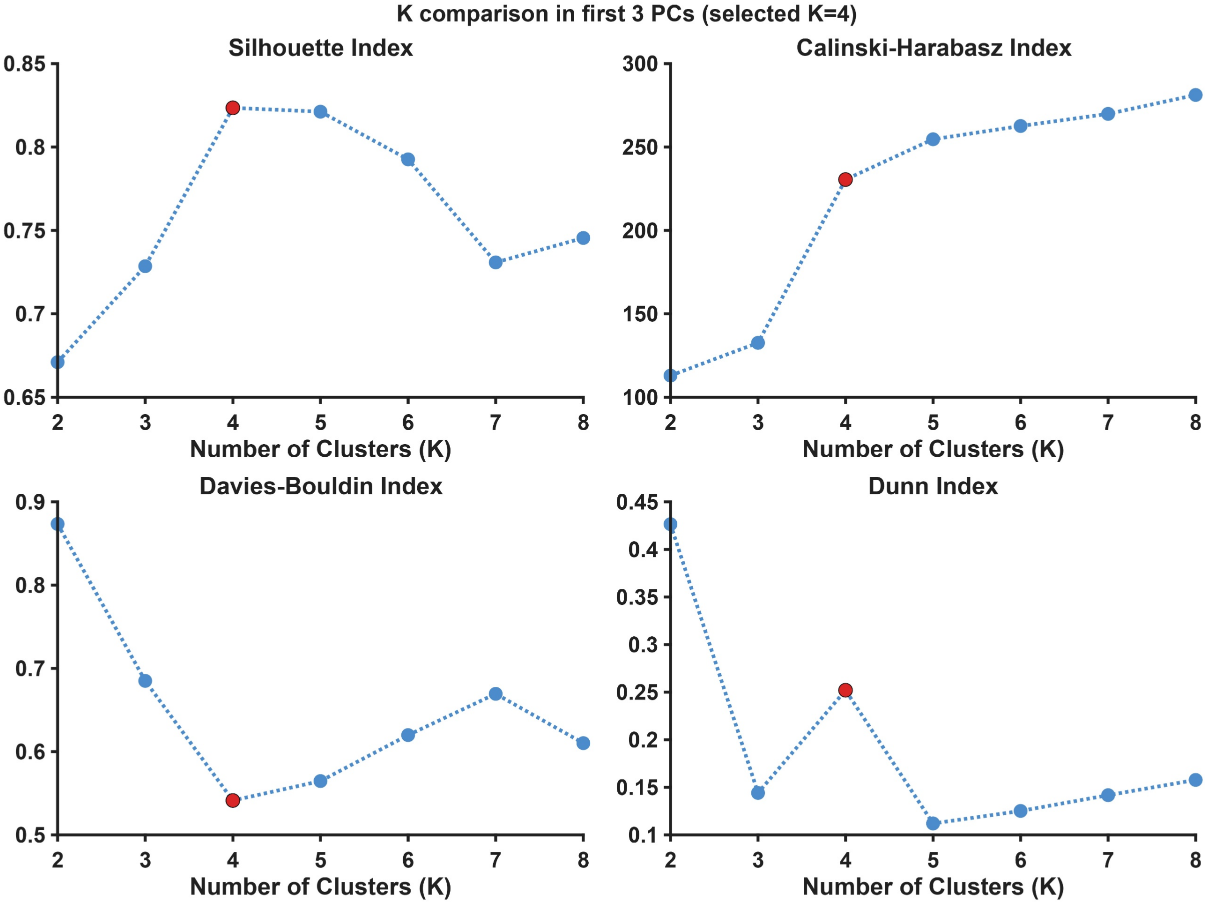


**Fig. S9. Evaluation of the number of k-means clusters.**

Cluster validity indices were evaluated for k-means solutions with $K = 2–8$ in the PCA state space. The red marker indicates the selected solution with $K = 4$. This solution showed the highest silhouette index and the lowest Davies–Bouldin index, together with favorable Calinski–Harabasz and Dunn values, supporting the use of four clusters for subsequent trajectory analysis.

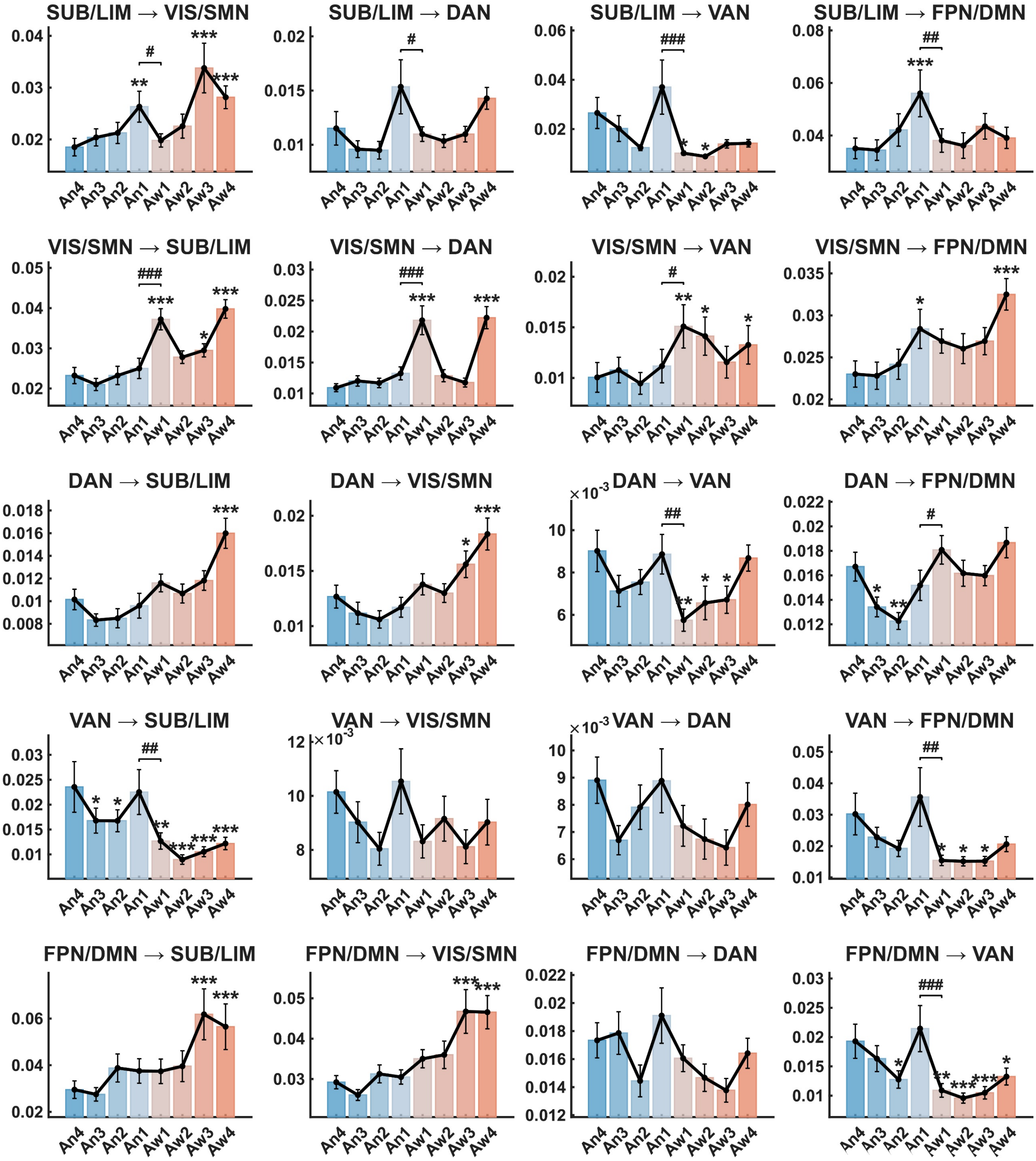


**Fig. S10. Directed connectivity among five functional network subgroups from anesthesia to wakefulness.**

Directed connectivity strength among five functional network subgroups from anesthesia to wakefulness. Blue bars represent anesthetized substates (An4–An1) and red bars represent awake substates (Aw1–Aw4). Asterisks indicate comparisons with An4 (*, $p < 0.05$; **, $p < 0.01$; ***, $p < 0.001$); number signs indicate the An1–Aw1 comparison ($^{\#}$, $p < 0.05$; $^{\#\#}$, $p < 0.01$; $^{\#\#\#}$, $p < 0.001$); LMM with false discovery rate (FDR) correction. Error bars represent SEM.
